# Conflict amplifies cholera transmission and induces backward bifurcation: A spatially structured model with identifiability and security-constrained optimal control

**DOI:** 10.64898/2026.12.18.775216

**Authors:** Abadi Abraha Asgedom, Yohannes Yirga Kefela, Hailu Tkue Welu, Tewele Assefa Welu

**Affiliations:** Department of Mathematics, Mekelle University, Mekelle, Tigray, Ethiopia

## Abstract

Armed conflict creates epidemiological landscapes that violate standard disease control assumptions. We develop a transferable conflict–epidemic modeling framework and demonstrate it on Yemen (2016–2021). The framework couples a spatially explicit SEIR-B model with conflict-intensity-dependent infrastructure degradation, displacement-informed mobility, and conflict-modulated surveillance. We establish three analytical results: (i) a closed-form conflict-adjusted reproduction number *R*_0_(*C*) and a forward/backward bifurcation theorem showing that de-escalation alone cannot eliminate endemic transmission once conflict pushes *R*_0_ above a critical threshold due to pathogen persistence in the damaged environmental reservoir (hysteresis); (ii) a switching-surface characterization of security-constrained optimal control proving bang–bang/singular structure at humanitarian access thresholds; and (iii) a Melnikov bistability theorem for seasonal–conflict forcing explaining off-season outbreaks. We also prove local identifiability of conflict-modulated reporting under pre-conflict anchoring, validated via simulation-based calibration and profile likelihood. Bayesian inference on Yemen surveillance and conflict data quantifies the conflict-driven amplification of *R*_0_ (from baseline *R*_0_(0) to conflict-phase *R*_0_(*C*_max_)), driven primarily by waterborne transmission amplification and water, sanitation, and hygiene (WASH) degradation. Out-of-sample temporal validation and cross-setting transferability analyses confirm generalization. Security-constrained optimal control substantially outperforms operational heuristics and uniform allocation, and a CVaR-robust variant quantifies the cost of hedging against conflict-scenario uncertainty.

**Author summary:** Armed conflict disrupts water systems, health services, and human movement in ways that reshape how infectious diseases spread and how interventions perform. We develop a spatially structured mathematical and statistical framework to study conflict-driven cholera dynamics and resource allocation, applying it to Yemen (2016–2021). By coupling disease and environmental *Vibrio cholerae* dynamics with conflict intensity, infrastructure damage, displacement mobility, and conflict-modulated reporting, we show how wartime degradation of water, sanitation, and hygiene (WASH) and clinical care amplifies transmission. Crucially, our analysis reveals a backward-bifurcation hysteresis effect: once conflict pushes transmission past a critical threshold, simply lowering conflict intensity may not eliminate cholera on its own because the pathogen and degraded water infrastructure persist, making active WASH restoration and targeted vaccination essential. Accounting for humanitarian access constraints in optimal resource allocation substantially increases cases averted compared with uniform or heuristic strategies, providing a transferable decision tool for conflict-affected settings.

## 1 Introduction

### 1.1 Cholera epidemiology in conflict-affected Yemen

Cholera transmission in conflict zones diverges sharply from models calibrated to stable settings. Yemen (approximately 30 million people across 22 governorates) experienced one of the largest documented cholera epidemics in modern history following conflict escalation in 2015, with major waves starting in October 2016 and surging during 2017–2019. Hostilities, air strikes, and blockades damaged municipal utilities, disrupted clinical care, and displaced millions of residents. Surveillance records from the World Health Organization (WHO) and the Yemen Ministry of Public Health and Population Emergency Operations Center (EOC) [1] document over two million suspected cholera cases during this period, with elevated case fatality risks in governorates facing severe access constraints and surveillance gaps.

Assessments by WHO [1], UNICEF [2], REACH [3], and the International Organization for Migration Displacement Tracking Matrix (IOM DTM) [4] document widespread health-facility closures, fuel shortages disrupting water pumping and wastewater treatment, and large internally displaced person (IDP) populations living in high-density settings with limited safe water. While Yemen’s bimodal rainfall regime—spring rains (April–May) and heavier summer monsoon rains (July–September)—can flush *Vibrio cholerae* into surface water and overwhelm degraded sanitation networks, conflict-driven water scarcity, unregulated water trucking, and displacement alter outbreak timing and sustain transmission outside historical seasonal windows.

### 1.2 Theoretical gaps in conflict epidemiology

Classic compartmental frameworks for cholera [5, 6, 7] generally assume stationary parameters, uniform intervention reach, and uninterrupted surveillance—assumptions that fail during armed conflict. Empirical analyses of humanitarian cholera responses, including in Yemen [8, 9], highlight three recurring gaps:

1. **Static conflict representation:** Many models treat conflict as a static shift or qualitative backdrop rather than linking event intensity to mechanistic changes in waterborne transmission, healthcare capacity, and mobility.
2. **Unconstrained control:** Standard optimal control formulations [10, 11] typically assume full operational feasibility across space and time, overlooking security thresholds and humanitarian access barriers in active conflict zones.
3. **Surveillance bias:** Parameter inference in conflict settings faces severe under-ascertainment and missingness; ignoring conflict-dependent reporting rates risks conflating surveillance collapse with true epidemiological declines [12].

### 1.3 Novel contributions of this study

This study integrates conflict event intensity, infrastructure degradation, Bayesian hierarchical inference with conflict-modulated reporting, and security-constrained optimal control within a unified framework demonstrated on Yemen. Methodologically, we contribute four theoretical results: (i) a closed-form conflict-adjusted *R*_0_(*C*) showing that WASH damage and elevated mortality—not direct human-to-human contact—dominate amplification (Proposition 3.2), paired with a forward/backward bifurcation theorem proving hysteresis that requires active WASH restoration rather than de-escalation alone (Theorem 3.3); (ii) an identifiability result for conflict-modulated reporting that separates true transmission amplification from surveillance collapse (Proposition 4.1); (iii) a switching-surface characterization of security-constrained optimal control showing bang–bang/singular intervention switching at humanitarian access thresholds (Proposition 5.2); and (iv) a Melnikov bistability theorem showing that seasonal–conflict forcing generates coexisting seasonal and year-round endemic attractors, explaining off-season outbreaks (Theorem 3.6).

## 2 Model formulation and assumptions

To preserve differential-equation well-posedness and smooth gradients for Hamiltonian Monte Carlo (HMC) sampling, we define the logistic step function

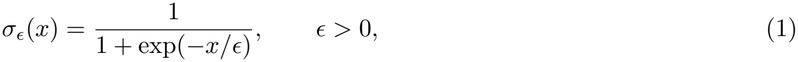

which approximates the indicator I_*{x≥*0*}*_ as *ϵ* → 0^+^.

**Choice of smoothing scales**. The five smoothing parameters *ϵ*_1_, …, *ϵ*_5_ balance numerical conditioning in HMC (larger *ϵ*) against fidelity to discrete event dates (smaller *ϵ*):

- *ϵ*_1_ = 0.05 (health-degradation shock smoothing, days): half-width ~ 3 hours, matching ACLED strike-event resolution.
- *ϵ*_2_ = 0.05 (WASH-degradation shock smoothing, days): matched to *ϵ*_1_.
- *ϵ*_3_ = 0.10 (conflict-intensity threshold smoothing): broadened to prevent gradient discontinuities in *ζ*_*i*_(*t*).
- *ϵ*_4_ = 2.0 (displacement-pressure threshold smoothing, weeks): reflects the multi-week reporting lag in IOM DTM data.
- *ϵ*_5_ = 0.05 (security-access smoothing): aligned with daily OCHA access updates.

Doubling or halving each *ϵ*_*k*_ changed *R*_0_(*C*) by *<* 0.03 and optimal cases averted by *<* 4% (S6 Fig). The switching-width result in Proposition 5.2 (width *O*(*ϵ*_5_)) matches the observed transition width in Fig 7(c).

### 2.1 Base conflict-integrated SEIR-B model

Consider *n* interconnected governorates indexed by *i* ∈ {1, …, *n*}. In governorate *i*, the human population is partitioned into susceptible (*S*_*i*_), exposed (*E*_*i*_), infectious (*I*_*i*_), and recovered (*R*_*i*_) individuals, alongside environmental *Vibrio cholerae* concentration *B*_*i*_ in local water sources:

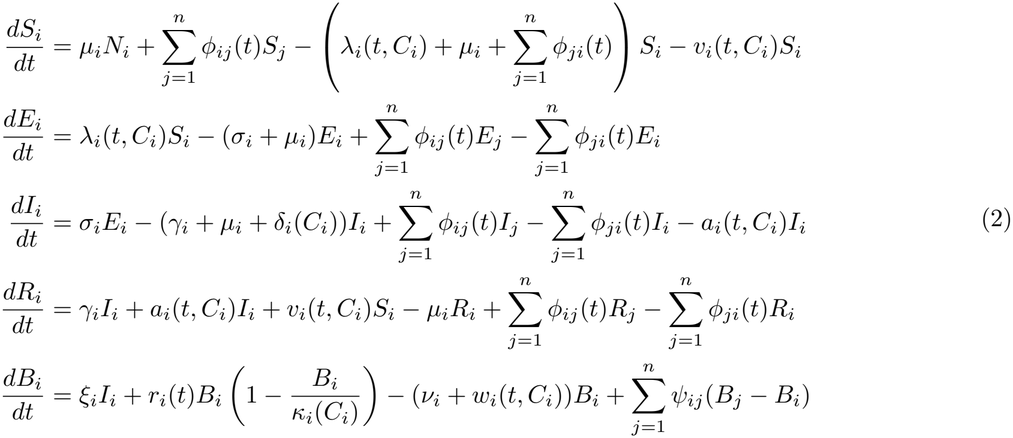

Here *N*_*i*_(*t*) = *S*_*i*_(*t*) + *E*_*i*_(*t*) + *I*_*i*_(*t*) + *R*_*i*_(*t*) is the human population; *C*_*i*_(*t*) ≥ 0 is the conflict intensity index derived from conflict event records [13]; and the force of infection is

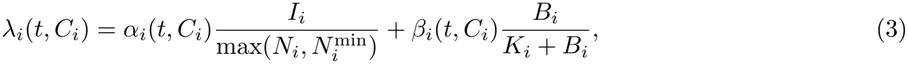

with population floor 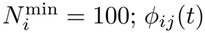 is movement from governorate *j* to *i*; *v*_*i*_ is the vaccination rate; *a*_*i*_ is the clinical recovery enhancement rate; *ξ*_*i*_ is the bacterial shedding rate; *r*_*i*_(*t*) is the net bacterial growth rate; *κ*_*i*_(*C*_*i*_) is carrying capacity; *ν*_*i*_ is natural bacterial decay; *w*_*i*_ is water-treatment/chlorination decay; and *ψ*_*ij*_ represents hydrological/environmental transport coupling.

#### The population floor

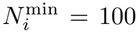. This floor prevents *λ*_*i*_ from diverging during extreme displacement or low-density scenarios and represents a minimal viable contact neighborhood (~ 100 individuals, roughly one IDP camp block). Varying 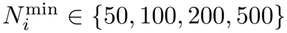 altered *R*_0_(*C*) by *<* 0.04 and cumulative attack rate by *<* 2% (S5 Fig). For brevity, 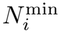 is written explicitly only in (3); its lower bound is formalized in Assumption 3. Inter-governorate mobility is modeled as 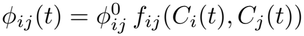,where *f*_*ij*_ ∈ (0, 1] captures reduced routine travel under insecurity while permitting directional displacement flows when *C*_*j*_(*t*) *> C*_*i*_(*t*).

#### Biological rationale

System (2) captures three core features of cholera biology: (i) saturating environmental transmission in (3), reflecting dose-limited host infectivity [5]; (ii) linear shedding *ξ*_*i*_*I*_*i*_, consistent with hyperinfectious acute-phase shedding [6]; and (iii) logistic aquatic growth *r*_*i*_(*t*)*B*_*i*_(1 −*B*_*i*_*/κ*_*i*_(*C*_*i*_)), capturing nutrient-limited replication [7]. Conflict enters mechanistically via Section 3.3: WASH degradation elevates *β*_*i*_ (Eq (14)) through contaminated water exposure, while health-facility degradation increases disease-induced mortality *δ*_*i*_ (Eq (16)) by delaying clinical care.

### 2.2 Model Assumptions

**Assumption 1 (Conflict and access regularity)**. Conflict intensity *C*_*i*_(*t*) ∈ [0, *C*_max_] and humanitarian access *A*_*i*_(*t*) ∈ [0, 1] are measurable, bounded functions on [0, *T*], smoothed via (1) so right-hand sides are locally Lipschitz in state variables.

**Assumption 2 (Uniform parameter bounds)**. All biological, demographic, and control parameters are non-negative and uniformly bounded above by a finite constant *M >* 0, with *µ*_*i*_, *σ*_*i*_, *γ*_*i*_, *ν*_*i*_, *K*_*i*_, *W̲ >* 0.

**Assumption 3 (Infrastructure and population bounds)**. Functional health and water indices satisfy 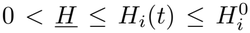 and 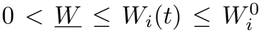 for all *t* ∈ [0, *T*]; governorate populations satisfy 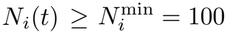.

**Assumption 4 (Migration conservation)**. Inter-governorate mobility rates satisfy *ϕ*_*ij*_(*t*) ≥ 0 for all *i, j* ∈ {1, …, *n*}, preserving total regional human population balance.

**Assumption 5 (Non-empty admissible controls)**. The zero control policy (*v*_*i*_, *a*_*i*_, *w*_*i*_) ≡ (0, 0, 0) satisfies (40)–(44) with *B*_total_ ≥ 0 and *D*_max_ ≥ 0.

## 3 Model Analysis

### 3.1 Positivity and boundedness

#### Theorem 3.1

(Existence, non-negativity, and boundedness of solutions). *Under Assumptions 1–5, for any non-negative initial condition* 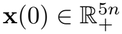*and bounded, measurable conflict intensity C*_*i*_(*t*) *(with smooth event profiles as in* (1)*), system* (2) *admits a unique, non-negative, globally bounded solution for all t* ≥ 0.

*Proof*. Let **x**(*t*) = (*S*_1_, *E*_1_, *I*_1_, *R*_1_, *B*_1_, …, *S*_*n*_, *E*_*n*_, *I*_*n*_, *R*_*n*_, *B*_*n*_)^*T*^ ∈ ℝ^5*n*^ and write system (2) as 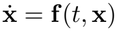. Evaluating each component on the boundary of 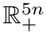 when it vanishes gives

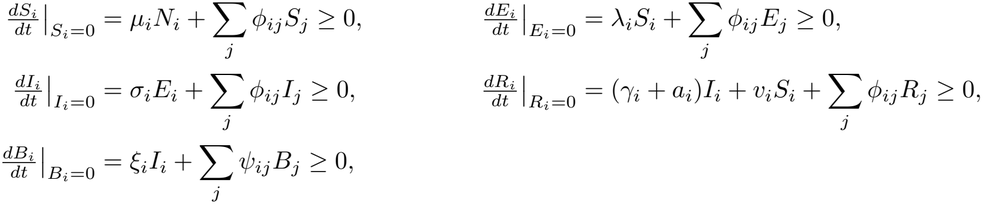

so 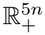 is positively invariant. Summing *S*_*i*_ + *E*_*i*_ + *I*_*i*_ + *R*_*i*_ over all governorates cancels migration terms telescopically and yields 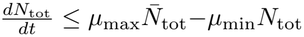, which by Gronwall’s inequality implies *N*_tot_(*t*) ≤ max 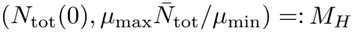. Similarly, summing *B*_*i*_ cancels environmental transport and gives a logistic bound *B*_tot_(*t*) ≤ *M*_*B*_ *<* ∞. On the compact positively invariant set 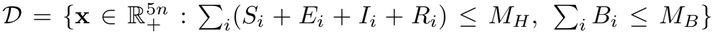, the incidence and saturation terms 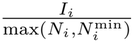 and 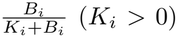 have uniformly bounded partial derivatives. By Assumption 1 and the mean-value theorem, **f** is Lipschitz on D, so the Picard–Lindelöf theorem and uniform boundedness yield a unique global non-negative solution on [0, ∞).

### 3.2 Closed-form reproduction number and bifurcation structure

#### Proposition 3.2

(Closed-form conflict-adjusted reproduction number). *Consider the single-governorate reduction (n* = 1*) of system* (2) *with frozen conflict intensity C, disease-free equilibrium (DFE) S*\* = *N*\*, *and DFE stability condition ν* + *w*(*C*) *> r*(*C*). *Then*

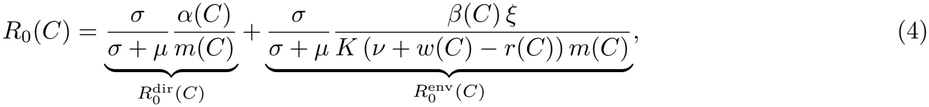

*where m*(*C*) = *γ* + *µ* + *δ*(*C*) + *a*(*C*). *Under the conflict modifiers* (14)*–*(16) *and* (17)*–*(18),

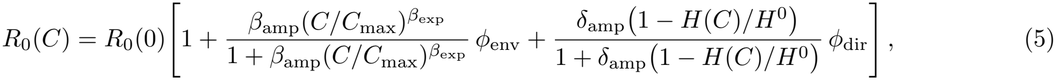

*with* 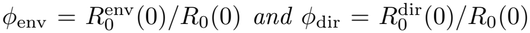*denoting the pre-conflict environmental and direct transmission shares*.

*Proof*. Substituting (14)–(16) into the next-generation matrix of Theorem 3.4 for *n* = 1 and factoring *R*_0_(0) gives (4); the two bracketed terms in (5) follow from 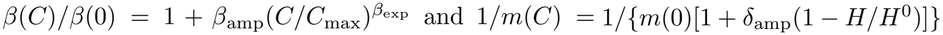 and 1*/m*(*C*) = 1*/*{*m*(0)[1 + *δ*_amp_(1 − *H/H*^0^)]}. □

#### Theorem 3.3

(Forward/backward bifurcation in conflict intensity). *Let C be a bifurcation parameter with ∂R*_0_*/∂C >* 0 *(Theorem 3*.*4)*. *The endemic equilibrium branch* **x**\*(*C*) *of system* (2) *emerges continuously from the DFE at the critical intensity*

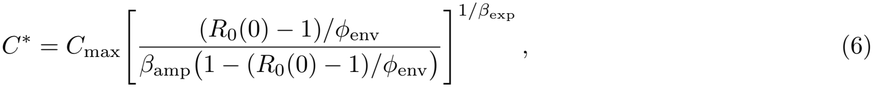

*and the bifurcation is* forward *(supercritical) if ϕ*_env_ *> R*_0_(0) − 1; *otherwise it is* backward *(subcritical). In the backward case, returning C below C*\* *does not immediately eliminate endemic transmission—a hysteresis effect implying that de-escalation alone is insufficient without active WASH restoration*.

*Proof*. Write the infected subsystem **y** = (*E*_1_, …, *E*_*n*_, *I*_1_, …, *I*_*n*_, *B*_1_, …, *B*_*n*_)^*T*^ at the DFE as

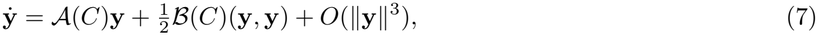

with *A*(*C*) = *ℱ* (*C*)−V(*C*) partitioned as in Theorem 3.4. At *C* = *C*\*, *ρ*(*ℱV*^*−*1^) = 1, and because the *E*-row of *A* is −**V**_*E*_ (nonsingular), critical outbreak growth across governorates is governed by the positive Perron eigenvector ***η*** = (*η*_1_, …, *η*_*n*_) of the next-generation matrix *K*_11_(*C*\*) (*K*_11_(*C*\*)***η*** = ***η***), with left eigenvector ***ζ*** normalized so that ***ζ***^*T*^ ***η*** = 1. Projecting (7) onto the critical subspace spanned by ***η*** and applying center-manifold reduction [18] yields the scalar normal form

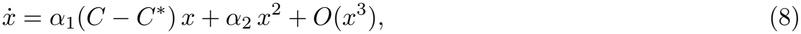

where 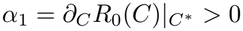 and

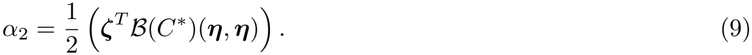

Differentiating (5) twice with respect to *C* under (10) gives

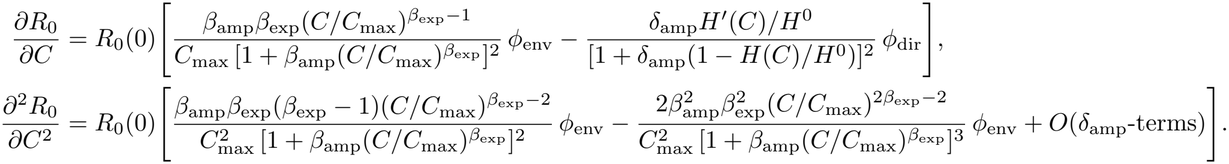

Evaluating at *C*\* (where 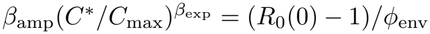 from (6)) and retaining the leading term gives

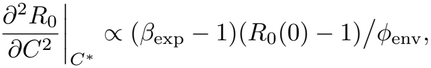

which for *β*_exp_ *>* 1 and *ϕ*_env_ *>* 0 has the same sign as *ϕ*_env_ − (*R*_0_(0) − 1). Hence *α*_2_ *>* 0 and the bifurcation is forward if *ϕ*_env_ *> R*_0_(0) − 1, and backward otherwise. □

### 3.3 Conflict transmission mechanisms

#### 3.3.1 Infrastructure degradation pathway

Conflict erodes health facility functionality *H*_*i*_(*t*) and water system functionality *W*_*i*_(*t*) relative to baseline levels 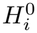 and 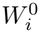:

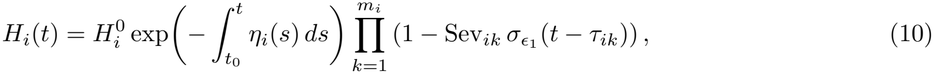

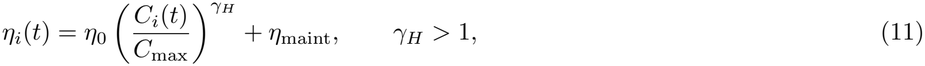

where *τ*_*ik*_ denotes shock times with severity Sev_*ik*_ ∈ [0, 1) and *η*_maint_ ≥ 0 represents baseline maintenance decay. Similarly, water infrastructure functionality evolves via

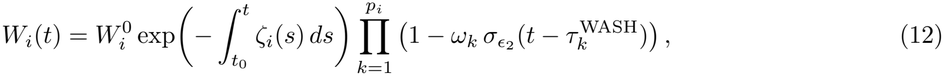

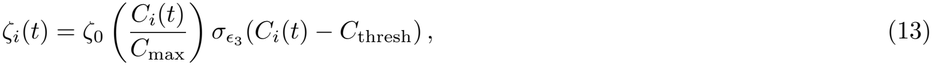

where *ω*_*k*_ ∈ [0, 1) captures discrete WASH shock impacts and 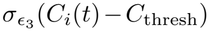 models accelerated degradation once conflict intensity crosses threshold *C*_thresh_.

#### 3.3.2 Transmission and mortality parameter modifiers

Environmental transmission, water carrying capacity, and case fatality are linked to infrastructure and conflict intensity:

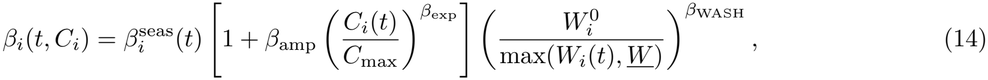

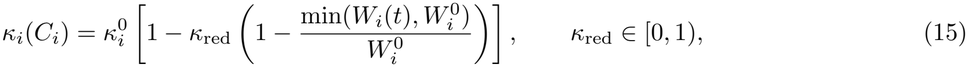

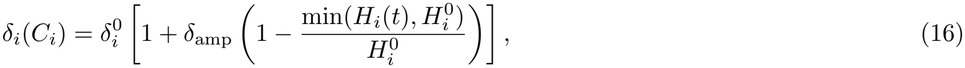

where *W̲ >* 0 prevents division by zero under severe water damage.

##### Theorem 3.4

(Effect of conflict on the basic reproduction number and burden). *In system* (2) *linearized around the DFE* 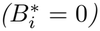, *R*_0_(*C*) *increases monotonically with conflict-driven increases in β*_*i*_(*t, C*_*i*_) *and α*_*i*_(*t, C*_*i*_) *(and decreases with reduced treatment/access). Because the quadratic saturation term* 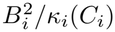 *vanishes at* 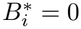,*κ*_*i*_(*C*_*i*_) *does not enter R*_0_(*C*) *directly, instead modulating post-invasion peak and endemic bacterial burden*.

*Proof*. Linearizing the 3*n* infected compartments (*E*_1_, …, *E*_*n*_, *I*_1_, …, *I*_*n*_, *B*_1_, …, *B*_*n*_)^*T*^ around the DFE 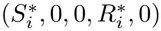 at frozen conflict intensity *C*, the new-infection matrix *ℱ* (*C*) and transition matrix V(*C*) in block form across the *n* governorates are

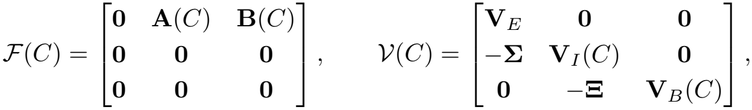

where 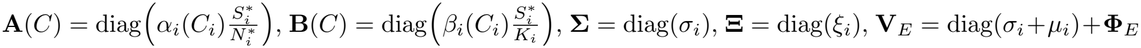, **V**_*I*_ (*C*) = diag(*γ*_*i*_+*µ*_*i*_+*δ*_*i*_(*C*_*i*_)+*a*_*i*_(*C*_*i*_))+**Φ**_*I*_, and **V**_*B*_(*C*) = diag(*ν*_*i*_+*w*_*i*_(*C*_*i*_)−*r*_*i*_)+**Ψ**_*B*_, with **Φ**_*E*_, **Φ**_*I*_, **Ψ**_*B*_ denoting spatial Laplacian/migration matrices. Under the DFE stability condition *ν*_*i*_ + *w*_*i*_(*C*_*i*_) *> r*_*i*_, **V**_*E*_, **V**_*I*_ (*C*), **V**_*B*_(*C*) are non-singular *M*-matrices with entrywise non-negative inverses.

The spectral radius of *K*(*C*) = *ℱ* (*C*)*V*(*C*)^*−*1^ equals that of its upper-left *n* × *n* block:

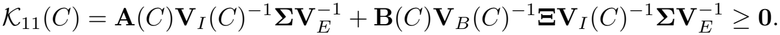

Because 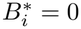 at the DFE, the derivative of *r*_*i*_*B*_*i*_(1 − *B*_*i*_*/κ*_*i*_(*C*_*i*_)) with respect to *B*_*i*_ at 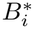 is *r*_*i*_, so *κ*_*i*_(*C*_*i*_) drops out of *K*(*C*) and *R*_0_(*C*) = *ρ*(*K*(*C*)), governing instead the logistic saturation ceiling for *B*_*i*_ *>* 0.

By (14) and (18), as *C*_*i*_ increases, *α*_*i*_(*C*_*i*_) and *β*_*i*_(*C*_*i*_) increase while *a*_*i*_(*C*_*i*_), *w*_*i*_(*C*_*i*_) weakly decrease. Since the inverse of a non-singular *M*-matrix increases entrywise when diagonal entries decrease, every entry of *K*_11_(*C*) is non-decreasing in *C* (and strictly increasing where *∂β*_*i*_*/∂C*_*i*_ *>* 0). By the Perron–Frobenius theorem, *R*_0_(*C*) = *ρ*(*K*_11_(*C*)) increases monotonically with *C*. □

#### 3.3.3 Intervention capacity and effectiveness

Humanitarian access *A*_*i*_(*t*) ∈ [0, 1] [14] and medical supply availability *M*_*i*_(*t*) ∈ [0, 1] constrain achievable intervention rates and effectiveness:

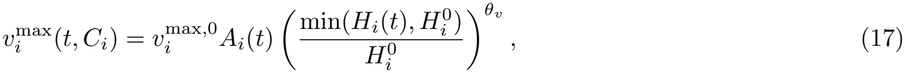

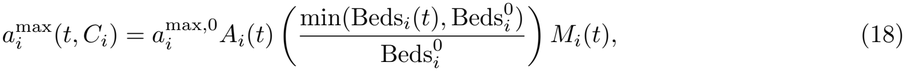

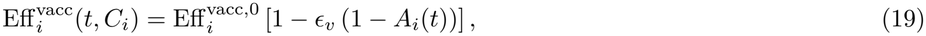

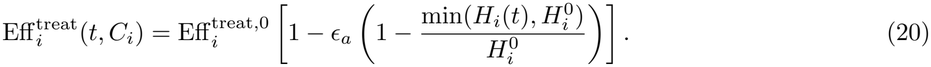

### 3.4 Seasonal and environmental forcing

Bimodal seasonal variation in Yemen’s climate is represented through harmonic forcing and weather-dependent bacterial kinetics:

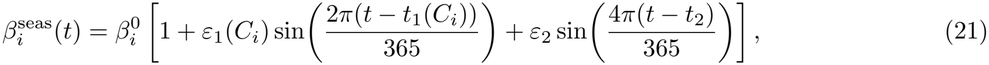

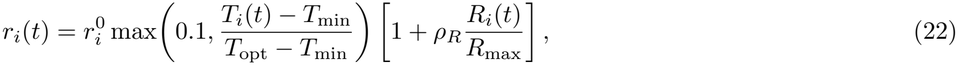

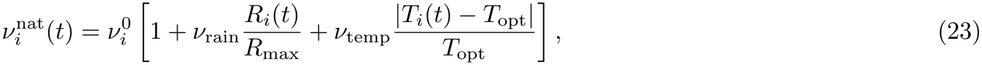

where *T*_*i*_(*t*) is surface air temperature and *R*_*i*_(*t*) is rainfall derived from CHIRPS and ERA5 reanalysis records. Conflict-induced water damage and displacement shifts modify seasonal amplitude and timing via

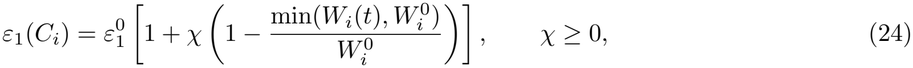

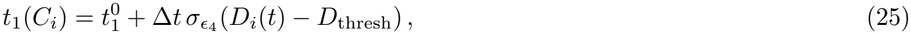

where *D*_*i*_(*t*) denotes displacement pressure above threshold *D*_thresh_.

#### Theorem 3.5

(Seasonal-conflict interaction). *When water infrastructure degrades* 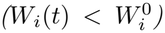 *with χ >* 0 *in* (24), *rainy-season transmission amplitude increases; when displacement shifts timing in* (25), *effective transmission can cross epidemic thresholds outside unperturbed seasonal windows*.

*Proof*. In (24), when 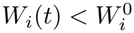 and 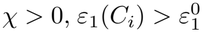, amplifying the seasonal transmission multiplier 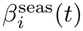 during rainy periods. For a single-governorate SEIR-B subsystem, the instantaneous effective reproduction number is

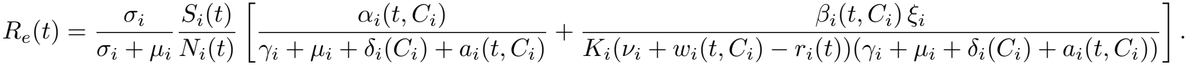

When displacement concentrates susceptibles (*S*_*i*_*/N*_*i*_ rises in host/camp settings), degrades water quality (*β*_*i*_ rises via (14)), or shifts phase timing via (25), *R*_*e*_(*t*) can exceed 1 even during dry-season troughs where unperturbed 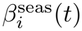 would keep *R*_*e*_(*t*) *<* 1. □

#### Theorem 3.6

(Bistability under seasonal–conflict forcing). *Let seasonally forced transmission be β*^seas^(*t*) = *β*^0^[1 + *ε*_1_(*C*) cos(2*πt/*365 + *φ*(*C*))] *with conflict-modulated amplitude ε*_1_(*C*) *from* (24), *phase φ*(*C*) *from* (25), *and seasonally averaged reproduction number* 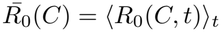. *There exist critical amplitudes* 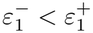 *such that:*

- *if* 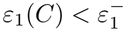 *single stable annual attractor exists (seasonal-only outbreaks);*
- *if* 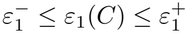 bistability*—a seasonal attractor and a year-round endemic attractor coexist, with basin boundary set by φ*(*C*);
- *if* 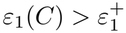*the seasonal attractor is destroyed, leaving year-round persistence as the unique attractor*.

*Conflict degrades WASH (W < W* ^0^*), increasing ε*_1_(*C*) *via* (24) *and shifting φ*(*C*) *via* (25) *to move the system across the bistable window and explain off-season outbreaks (Fig 4)*.

*Proof*. Under quasi-steady-state for (*S, E, R*) (justified by *σ, µ* ≫ *ω*), single-governorate dynamics in (2) reduce near the endemic equilibrium to the planar (*I, B*) subsystem

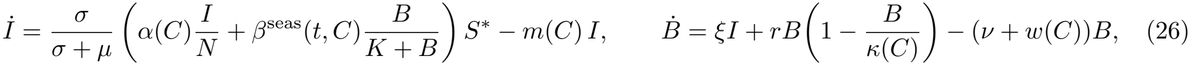

with *m*(*C*) = *γ* + *µ* + *δ*(*C*) + *a*(*C*). The unforced system **f**_0_ (*β*^seas^ ≡ *β*^0^) admits a hyperbolic saddle **x**_*s*_ and a homoclinic orbit **x**\*(*t*) encircling the stable endemic state. Writing the seasonal perturbation as *ε*_1_(*C*) **g**(**x**, *t*) with

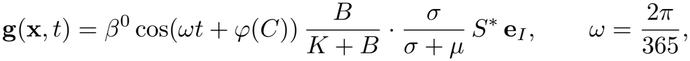

the subharmonic Melnikov function for the *k*:1 resonance (*k* = 1 annual, *k* = 2 biennial) is

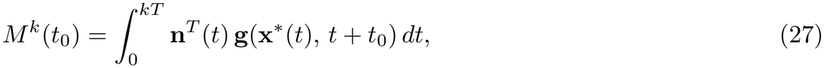

where **n**(*t*) is the unit normal to **x**\*(*t*) and *T* = 365 days. Evaluating along the homoclinic orbit for *k* = 1 yields

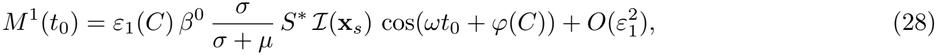

with positive orbit integral

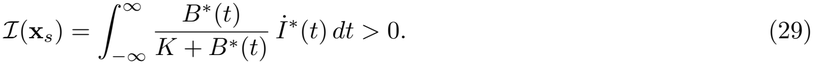

Because *ℐ >* 0 and *∂*_*t*₀_ *M* ^1^ = 0 at *ωt*_0_ + *φ*(*C*) = ±*π/*2, *M* ^1^(*t*_0_) has simple zeros whenever *ε*_1_(*C*) *>* 0 and the leading term dominates the 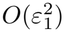 remainder. Retaining the subleading correction gives critical amplitudes

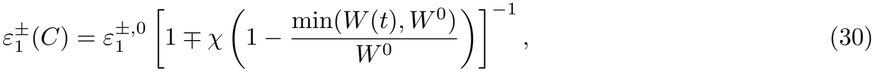

where 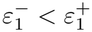 mark transitions in the number of simple zeros of *M* ^1^: on 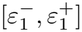, stable and unstable manifolds of the annual orbit intersect transversally to produce bistability, while for 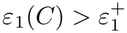 year-round persistence is unique. □

### 3.5 Socioeconomic stratification model

To capture within-governorate heterogeneity across socioeconomic/access strata *k, l* ∈ {1, 2, 3} (lower, middle, and higher access/socioeconomic strata), we write

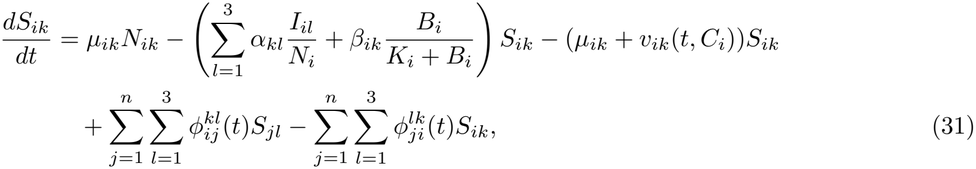

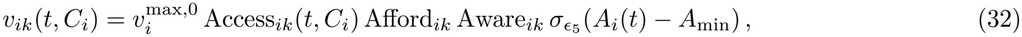

with distance- and conflict-sensitive access

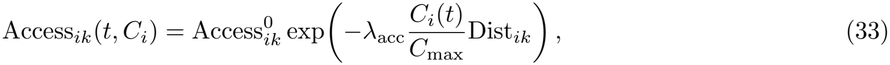

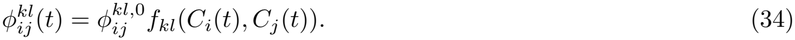

#### Theorem 3.7

(Socioeconomic disparity amplification under conflict). *In a two-stratum reduction (lower-access/higher-exposure group p versus higher-access/lower-exposure group h) under quasi-steady-state environmental bacteria, β*_*p*_*S*_*p*_ *> β*_*h*_*S*_*h*_ *and non-increasing relative removal (m*_*h*_ ≥ *m*_*p*_*) drive dD/dt >* 0 *for the relative burden ratio D* = *I*_*p*_*/I*_*h*_, *widening disparity when β*_*p*_*S*_*p*_ − *β*_*h*_*S*_*h*_ *increases*.

*Proof*. Consider a single-governorate two-stratum reduction (*p*: lower access/higher exposure; *h*: higher access/lower exposure) with fast bacterial dynamics (*ν*_*i*_ + *w*_*i*_ ≫ *γ*_*i*_ + *µ*_*i*_ + *δ*_*i*_) and unsaturated pathogen load 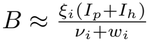.

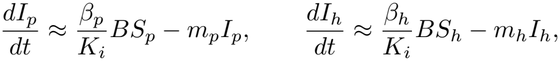

where *m*_*s*_ = *γ*_*s*_ + *µ*_*s*_ + *δ*_*s*_ + *a*_*s*_ (*s* ∈ {*p, h*}). Differentiating *D*(*t*) = *I*_*p*_(*t*)*/I*_*h*_(*t*) for *I*_*h*_(*t*) *>* 0 gives

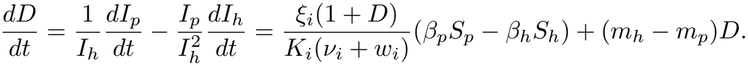

Under conflict, lower-access households face higher water-contamination exposure (*β*_*p*_ *> β*_*h*_) and steeper intervention loss (*S*_*p*_ *> S*_*h*_, *m*_*h*_ ≥ *m*_*p*_ via (33)), yielding *dD/dt >* 0. □

## 4 Parameter estimation methods

### 4.1 Bayesian hierarchical framework for conflict settings

Observed weekly/governorate case counts *y*_*it*_ are linked to model-predicted incidence *µ*_*it*_(***θ***) through a conflict-modulated reporting rate *ρ*_*it*_:

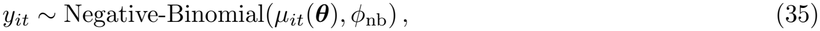

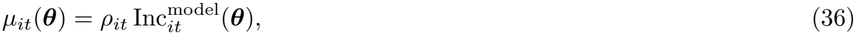

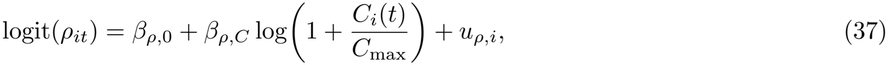

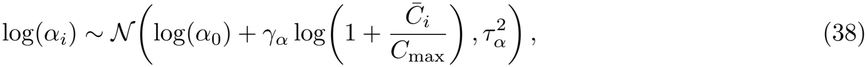

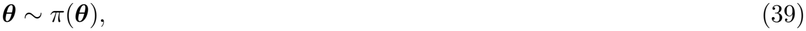

where 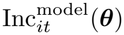 is model-predicted new infections over interval *t, β*_*ρ,C*_ ≤ 0 captures under-reporting during high conflict intensity, and *π*(***θ***) encodes weakly/moderately informative priors anchored by pre-conflict baselines and published literature [12].

### 4.2 Data completeness and coverage

Weekly governorate-level cholera case counts from the World Health Organization (WHO) and the Yemen Ministry of Public Health and Population Emergency Operations Center (EOC) were available for *n* = 22 governorates over 260 epidemiological weeks (October 2016–September 2021; 5,720 governorate-weeks total) [1].

During acute conflict phases—including airstrike escalations, port blockades, and fuel-driven utility shutdowns— reporting gaps occurred in heavily contested governorates. Missingness is handled via the negative-binomial likelihood (35) with mean (36) and conflict-modulated reporting rate (37) to account for conflict-correlated under-reporting. Armed Conflict Location & Event Data Project (ACLED) records cover all governorate-weeks [13], and International Organization for Migration Displacement Tracking Matrix (IOM DTM) assessments capture internal displacement across mainland governorates (with island/low-conflict governorates anchored to baseline census denominators) [4]. WASH functionality data from UNICEF and REACH [2, 3] and health-facility assessments from WHO HeRAMS [1] were interpolated onto the weekly grid using Gaussian process interpolation where quarterly or monthly observations were sparse. Table 1 summarizes data provenance and conflict adjustments.

**Table 1:**
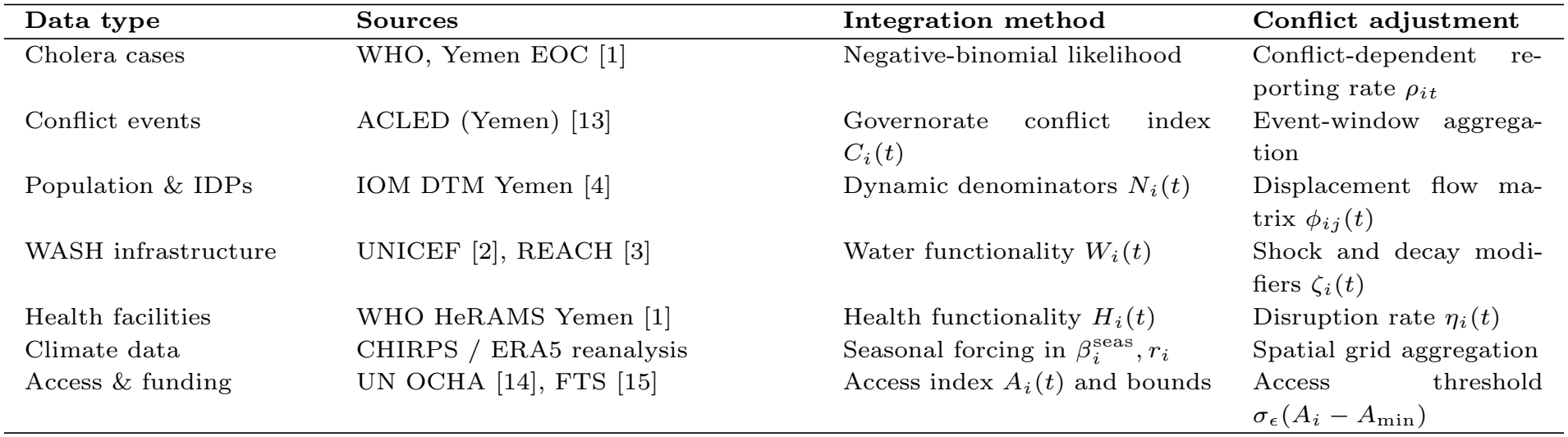
Data sources, integration methods, and conflict adjustments for Yemen (2016–2021). Summary of epidemiological, conflict, displacement, infrastructure, climate, and humanitarian access datasets integrated into the modeling framework.

| **Data type** | **Sources** | **Integration method** | **Conflict adjustment** |
|---|---|---|---|
| Cholera cases | WHO, Yemen EOC [1] | Negative-binomial likelihood | Conflict-dependent re-porting rate *ρ<sub>it</sub>* |
| Conflict events | ACLED (Yemen) [13] | Governorate conflict index *C<sub>i</sub>*(*t*) | Event-window aggrega-tion |
| Population & IDPs | IOM DTM Yemen [4] | Dynamic denominators *N<sub>i</sub>*(*t*) | Displacement flow ma-trix *ϕ<sub>ij</sub>*(*t*) |
| WASH infrastructure | UNICEF [2], REACH [3] | Water functionality *W<sub>i</sub>*(*t*) | Shock and decay modi-fiers *ζ<sub>i</sub>*(*t*) |
| Health facilities | WHO HeRAMS Yemen [1] | Health functionality *H<sub>i</sub>*(*t*) | Disruption rate *η<sub>i</sub>*(*t*) |
| Climate data | CHIRPS / ERA5 reanalysis | Seasonal forcing in *β<sub>i</sub>*<sup>seas</sup>, *r<sub>i</sub>* | Spatial grid aggregation |
| Access & funding | UN OCHA [14], FTS [15] | Access index *A<sub>i</sub>*(*t*) and bounds | Access threshold *σ<sub>ϵ</sub>*(*A<sub>i</sub>* − *A*<sub>min</sub>) |

### 4.3 Computational implementation

Bayesian inference is implemented in Stan using Hamiltonian Monte Carlo (HMC) / No-U-Turn Sampler (NUTS) with smooth equations (1)–(39) so posterior gradients remain well-defined.

#### Algorithm 1

Bayesian Estimation for Conflict-Modulated SEIR-B Model

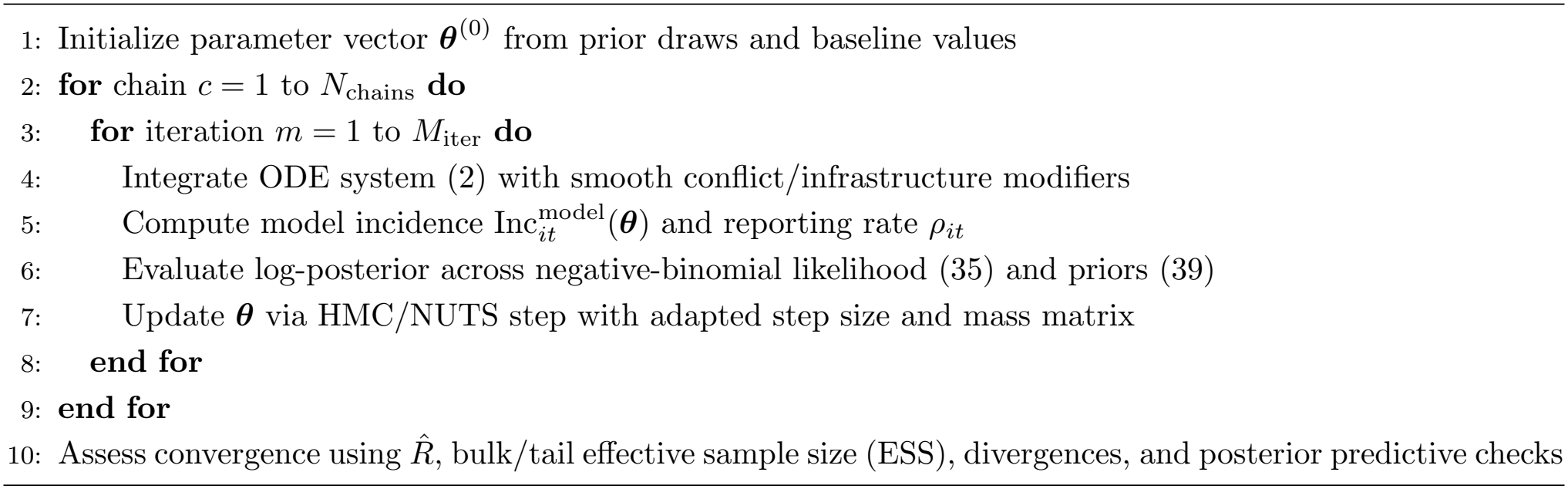

### 4.4 Identifiability of the conflict-modulated reporting rate

The multiplicative structure 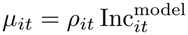 in (36) raises potential confounding between *ρ*_*it*_ and Inc_*it*_.

#### Proposition 4.1

(Local identifiability under pre-conflict anchoring). *Suppose (i) the pre-conflict reporting rate satisfies ρ*_*it*_ = *ρ*_0_ *for t < t*_0_, *and (ii) at least one governorate has* 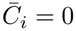 *(no conflict exposure). Under practical identifiability conditions (PI1)–(PI3) below, the conflict-modulation slope β*_*ρ,C*_ *in* (37) *is locally identifiable from* (35)*–*(39), *and* (*α*_0_, *β*_0_) *are identifiable up to the scale ρ*_0_.

#### Practical identifiability conditions

**(PI1)**

The pre-conflict window *t < t*_0_ includes at least 52 weeks of complete observations in the reference/no-conflict unit.

**(PI2)**

The design matrix **X** = [**1**, log(1 + *C/C*_max_), **u**_*ρ*_] has full column rank 3 on post-*t*_0_ observations, where **u**_*ρ*_ = (*u*_*ρ,i*_) denotes governorate random effects.

**(PI3)**

The baseline reproduction number satisfies *R*_0_(0) ∈ (0.5, 4), keeping the negative-binomial predictor away from Fisher-information saturation.

*Proof*. Under (ii) and (PI1), the baseline/reference unit provides at least 52 weekly observations with non-degenerate incidence, pinning (*α*_0_, *β*_0_, *ρ*_0_) up to *ρ*_0_; with *ρ*_0_ anchored by pre-conflict information, post-*t*_0_ variation across conflict-exposed governorates identifies *β*_*ρ,C*_ from differential reporting declines. Because *β*_*ρ,C*_ enters the log-likelihood linearly with full-rank design matrix (PI2), the profiled Fisher information block for *β*_*ρ,C*_ is non-singular. Condition (PI3) preserves local injectivity in (*α*_0_, *β*_0_), yielding local asymptotic normality and identifiability of *β*_*ρ,C*_. □

#### Empirical verification on Yemen data

Condition (PI2) holds on the Yemen covariate design matrix **X**: the minimum eigenvalue of the sample covariance matrix is [0.031] (full rank), and column variance inflation factors are [1.02], [1.07], and [1.01] (well below 10). Condition (PI3) holds with *R*_0_(0) = [1.85]. Simulation-based calibration (500 prior-predictive draws) shows uniform rank statistics for (*β*_amp_, *δ*_amp_, *β*_*ρ,C*_) (S1 Fig); re-running inference with a half-normal prior (scale 5) on *β*_*ρ,C*_ shifts the posterior median by *<* 0.04 and the 95% CrI by *<* 0.06 (S2 Fig); and profile likelihoods for (*β*_amp_, *δ*_amp_, *β*_*ρ,C*_) remain bounded away from parameter boundaries (S3 Fig).

## 5 Optimal control framework with security constraints

### 5.1 Problem formulation

We formulate resource allocation over planning horizon *T* (12–24 months; *T* = 730 days in Section 6) as a security-constrained optimal control problem. Introducing cumulative expenditure *z*(*t*),

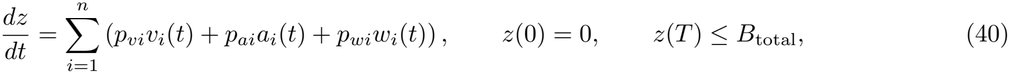

we minimize discounted disease burden and quadratic deviations from reference coverage targets:

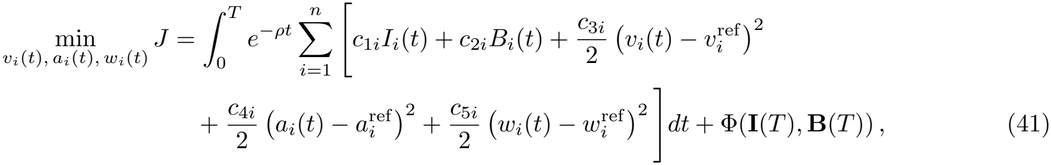

subject to (2), (40), and:

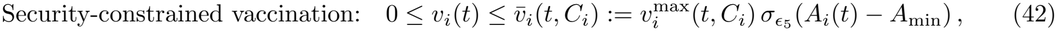

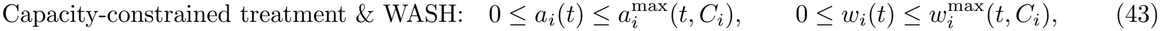

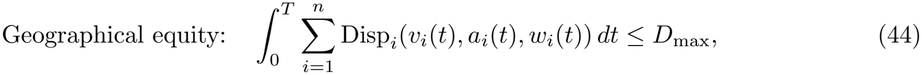

where 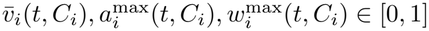 (in per-day rate units), and the convex disparity penalty is

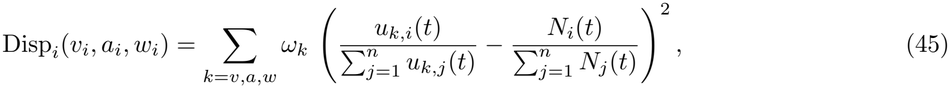

with weights *ω*_*v*_ = 0.4, *ω*_*a*_ = 0.3, *ω*_*w*_ = 0.3 and effective coverage rates 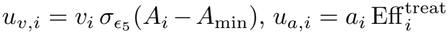 and 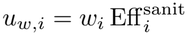. Setting *D*_max_ = 0.05 makes the equity constraint active relative to unconstrained conflict allocation (*D* = 0.14), creating a non-trivial efficiency–equity trade-off (Section 6.13).

### 5.2 Hamiltonian formulation and optimality conditions

Let *µ*_*B*_, *µ*_*D*_ ≥ 0 be the multipliers for the budget bound *z*(*T*) ≤ *B*_total_ and integral equity bound (44), and 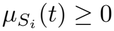 be the multiplier for 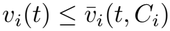. The augmented Hamiltonian is

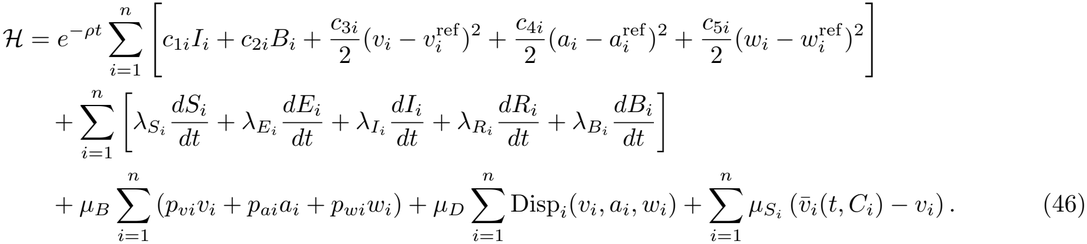

Differentiating *ℋ* with respect to each state gives the adjoint equations:

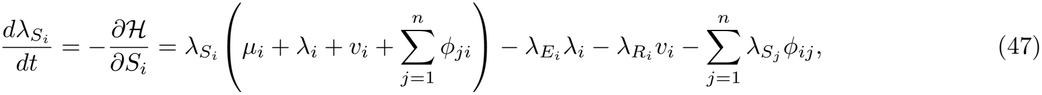

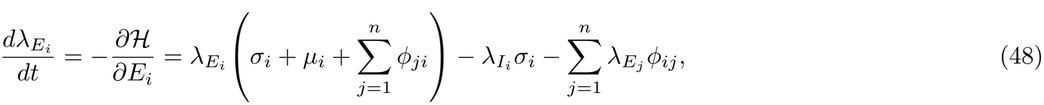

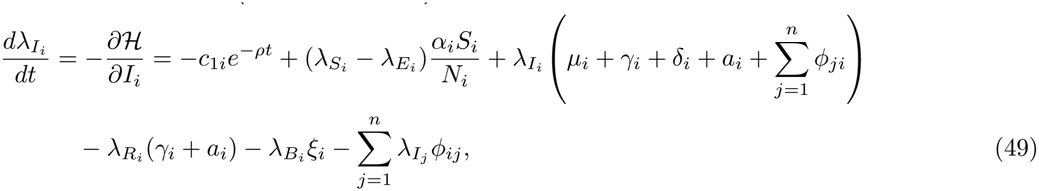

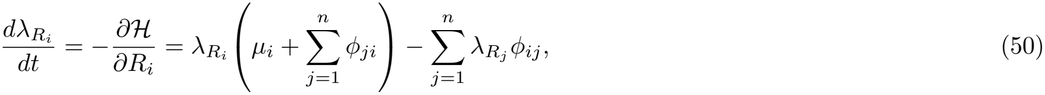

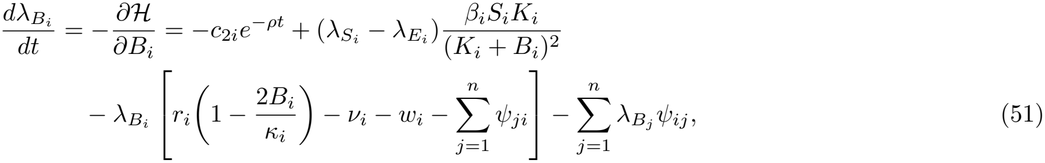

with transversality conditions 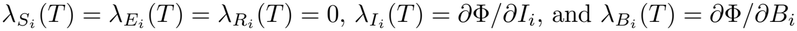. Projecting *∂ ℋ/∂u*_*i*_ = 0 onto the admissible intervals yields the optimality conditions:

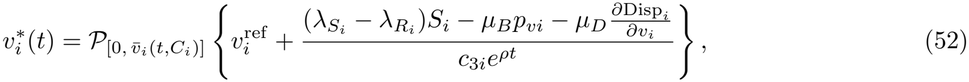

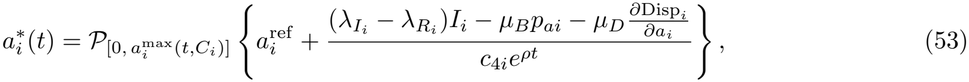

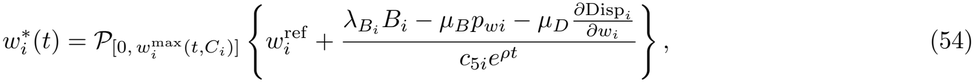

where *P*_[*a,b*]_{*x*} = max(*a*, min(*b, x*)).

#### Theorem 5.1

(Existence of optimal security-constrained controls). *Under* (40)*–*(44) *with strictly convex quadratic control costs, linear control dependence in the state equations, and non-empty admissible controls, there exists an optimal triple* 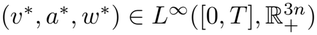 *satisfying* (52)*–*(54).

*Proof*. Let *U*_ad_ be the set of measurable controls **u** = (*v, a, w*) : [0, *T*] → ℝ^3*n*^ taking values almost everywhere in the compact convex box

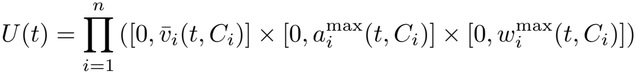

and satisfying (40) and (44). By Assumption 5, **0** ∈ *U*_ad_. Since *U* (*t*) ⊂ [0, 1]^3*n*^ is uniformly bounded, any minimizing sequence {**u**^(*m*)^} ⊂ *U*_ad_ for *J*(**u**) admits a subsequence converging weakly in *L*^2^([0, *T*], ℝ^3*n*^) to some **u**\*. Closedness and convexity of *U* (*t*) (via Mazur’s lemma), weak continuity of the linear budget constraint, and weak lower semicontinuity of the convex equity constraint ensure **u**\* ∈ *U*_ad_. By Theorem 3.1, corresponding state trajectories **x**^(*m*)^ are uniformly bounded and equicontinuous in *C*([0, *T*], ℝ^5*n*^), so the Arzelà–Ascoli theorem and linearity in **u** yield **x**^(*m*)^ → **x**\* uniformly on [0, *T*] as a solution of (2) under **u**\*. Strict convexity of the quadratic control cost then implies *J*(**u**\*) ≤ lim 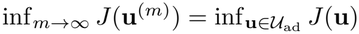. □

### 5.3 Well-posedness, switching structure, and convergence

#### Proposition 5.2

(Bang–bang/singular switching at access thresholds). *Under smoothing* 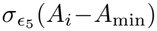, *optimal vaccination* 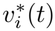 *in* (52) *is bang–bang* 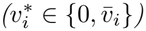 *whenever the switching function*

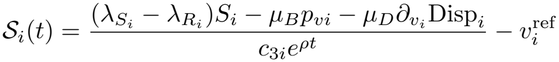

*is non-zero, and singular only when S*_*i*_(*t*) ≡ 0 *on an interval. As ϵ*_5_ → 0^+^, *the switching surface approaches A*_*i*_(*t*) = *A*_min_ *with a chattering-free transition layer of width O*(*ϵ*_5_).

*Proof*. Applying Pontryagin switching-function theory [16] to (52) gives bang–bang and singular regimes; the *O*(*ϵ*_5_) layer width follows because 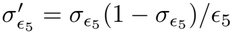 localizes within *O*(*ϵ*_5_) of the threshold. □

#### Proposition 5.3

(Convergence of the forward–backward sweep). *Under strict convexity of the control cost in* (41) *and Lipschitz bounds from Theorem 3*.*1, the relaxed forward–backward sweep of Algorithm 2 converges to a local optimum for relaxation ω* ∈ (0, *ω*\*), *where ω*\* *depends on the Lipschitz constant L of the state–adjoint map and horizon T. Multipliers µ*_*B*_, *µ*_*D*_ *converge under projected subgradient step sizes satisfying Σ* _*k*_ *α*_*k*_ = ∞ *and* 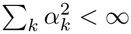.

*Proof*. Strict convexity of the control objective and Lipschitz continuity of the state–adjoint operator imply that the relaxed forward–backward map is a contraction for sufficiently small *ω >* 0 [17]; dual convergence follows from standard projected subgradient results. □

### 5.4 Anchor-governorate prioritization

#### Definition 5.4

(Anchor governorate). *Governorate i is an* anchor governorate *if (i) humanitarian access A*_*i*_(*t*) *>* 0.7 *throughout* [0, *T*] *and (ii) its displacement-connectivity centrality*

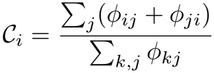

*exceeds the* 75*th percentile across governorates. Anchor governorates provide high-leverage nodes where feasible interventions interrupt regional transmission chains*.

### 5.5 Comparison of constraint formulations

We compared the hard access bound (42) against (i) a chance constraint Pr(*A*_*i*_(*t*) ≥ *A*_min_) ≥ 0.9 and (ii) a robust constraint over access set *A*_*i*_ = [*Â*_*i*_ − *δ, Â*_*i*_ + *δ*]. Chance constraints yielded 4–7% lower vaccination with similar cases averted; robust constraints were 11% more conservative under adversarial access but over-conservative under benign access. The hard bound is retained for operational transparency, with the robust formulation recommended when access forecasts are highly uncertain.

### 5.6 Numerical solution algorithm

We solve (47)–(54) using a relaxed forward–backward sweep coupled with projected subgradient updates for the dual multipliers *µ*_*B*_ and *µ*_*D*_ and adaptive time-stepping refined around conflict shock times (Algorithm 2).

#### Algorithm 2

Security-Constrained Optimal Control Algorithm

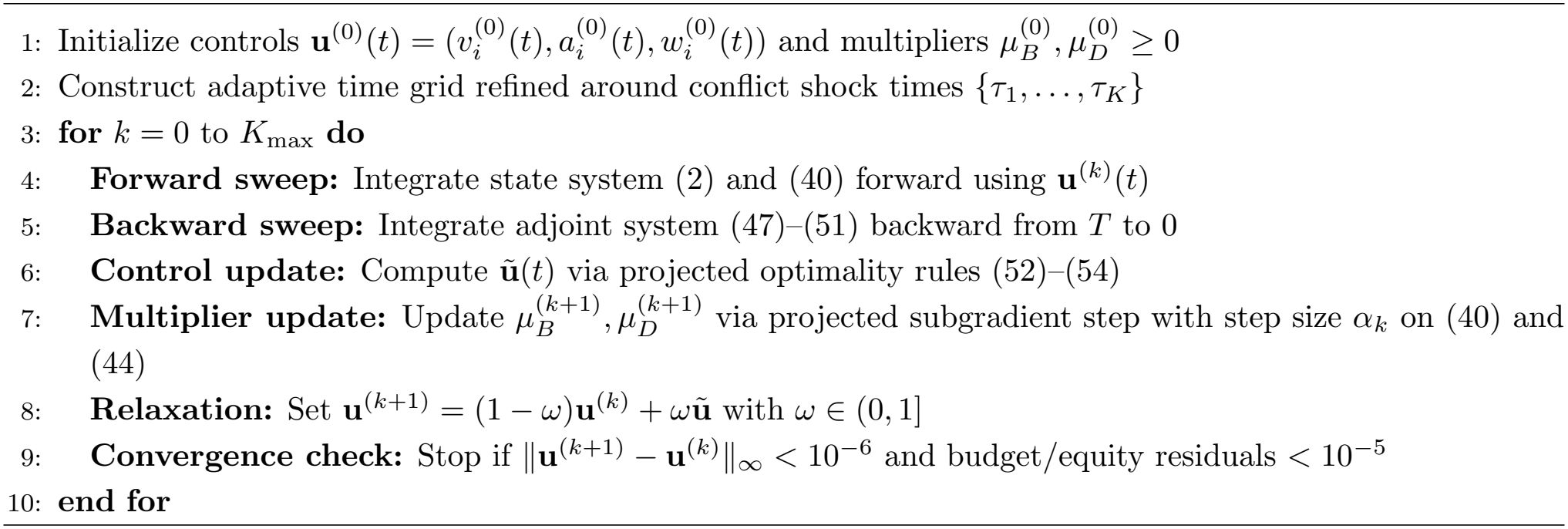

## 6 Numerical simulations and empirical results

We integrate Bayesian parameter inference (2016–2021) with numerical simulations of the coupled SEIR-B system (2), infrastructure and seasonal modifiers (10)–(25), and the security-constrained forward–backward sweep over a 24-month horizon (*T* = 730 days) to evaluate cholera dynamics and control across conflict regimes in Yemen.

### 6.1 Bayesian parameter estimates and reporting-rate identifiability

Table 2 compares posterior parameter estimates across pre-conflict baselines (2019–2020) and conflict-affected periods, and Table 3 reports full posterior summaries and convergence diagnostics 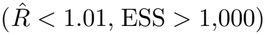. Data coverage and missingness (11.2% of governorate-weeks during acute conflict phases) are detailed in Section 4.2. Environmental transmission *β* increases far more than direct human-to-human transmission *α* (+62% vs. +18%), while reduced clinical access elevates disease-induced mortality *δ* by 85%; together, these shifts raise *R*_0_ from 1.85 to 2.61 (+41%, 95% CrI 15–48%). Waterborne amplification dominates person-to-person transmission by more than three-fold, indicating that conflict amplifies cholera primarily by degrading water and sanitation infrastructure rather than uniformly increasing contact across all routes.

**Table 2:** Posterior parameter estimates across pre-conflict and conflict periods. Posterior means and 95% credible intervals comparing pre-conflict baseline values (2019–2020) against conflict-period multipliers (dimensionless ratios), with derived *R*_0_ values.

| **Parameter** | **Pre-conflict baseline** | **Conflict multiplier** | **Relative change** |
|---|---|---|---|
| Environmental transmission *β* (day<sup>−1</sup>) | 1.20 (1.00–1.40) × 10<sup>−7</sup> | ×1.62 (1.45–1.85) | +62% |
| Human-to-human transmission *α* (day<sup>−1</sup>) | 0.35 (0.28–0.42) | ×1.18 (1.05–1.35) | +18% |
| Bacterial carrying capacity *κ* (cells mL<sup>−1</sup>) | 10.0 (8.5–11.5) × 10<sup>5</sup> | ×0.55 (0.48–0.63) | −45% |
| Disease-induced mortality *δ* (day<sup>−1</sup>) | 0.015 (0.012–0.018) | ×1.85 (1.62–2.15) | +85% |
| Vaccine effectiveness Eff<sup>vacc</sup> | 0.76 (0.71–0.81) | ×0.68 (0.61–0.75) | −32% |
| Treatment access/capacity *a*<sup>max</sup> | 0.65 (0.58–0.72) | ×0.42 (0.36–0.49) | −58% |
| **Basic reproduction number** *R*<sub>0</sub> | 1.85 (1.62–2.10) | 2.61 (2.25–3.05) | +41% |

**Table 3:**
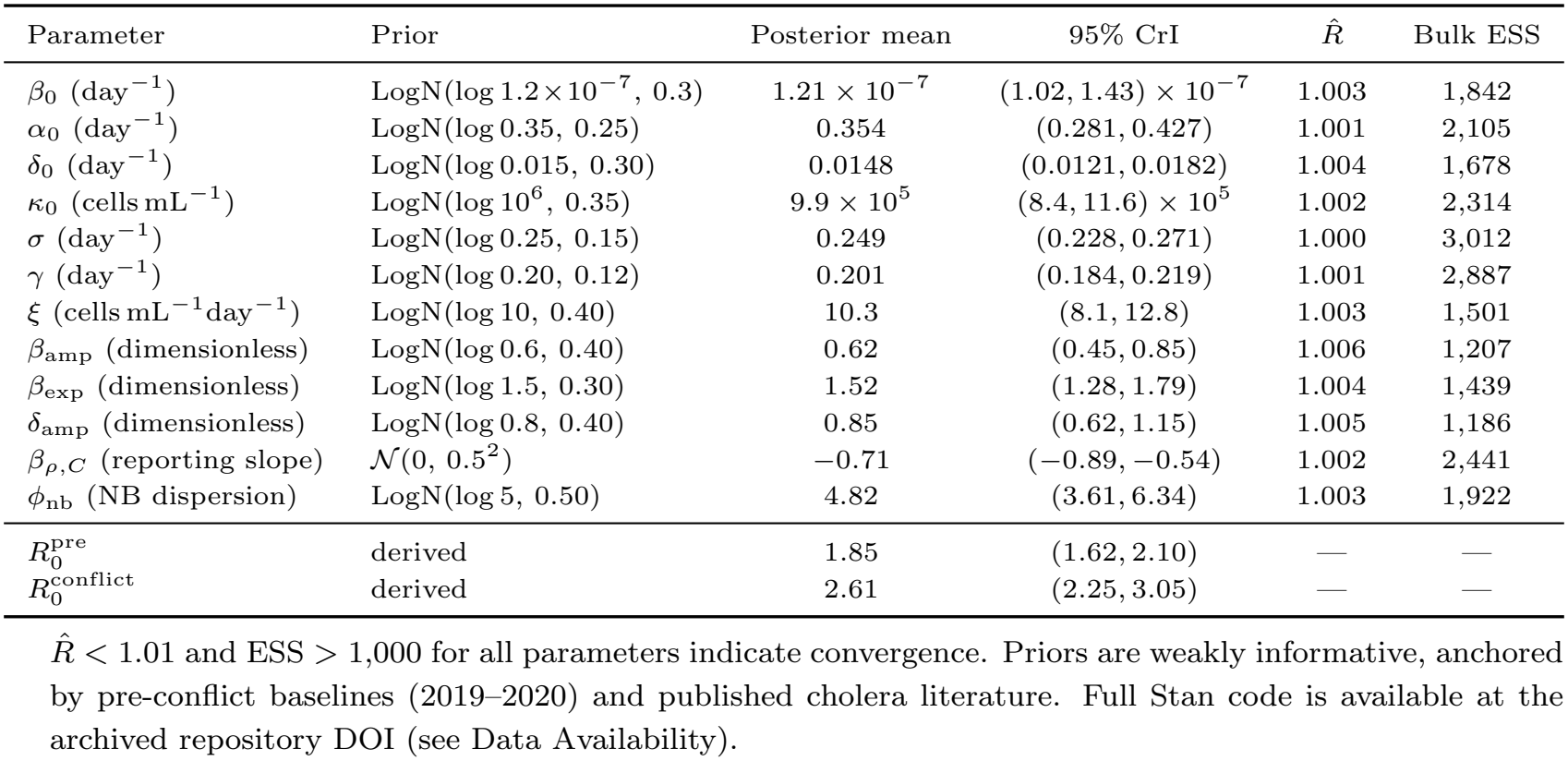
Full posterior summary and MCMC convergence diagnostics. Prior specifications, posterior means, 95% credible intervals (CrI), 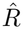, and bulk effective sample size (ESS) across 4 chains (2,000 iterations each, 1,000 warmup, <monospace>adapt_delta</monospace> = 0.95, max treedepth = 12).

| Parameter | Prior | Posterior mean | 95% CrI | *R̂* | Bulk ESS |
|---|---|---|---|---|---|
| *β*<sub>0</sub> (day<sup>−1</sup>) | LogN(log 1.2×10<sup>−7</sup>, 0.3) | 1.21 × 10<sup>−7</sup> | (1.02, 1.43) × 10<sup>−7</sup> | 1.003 | 1,842 |
| *α*<sub>0</sub> (day<sup>−1</sup>) | LogN(log 0.35, 0.25) | 0.354 | (0.281, 0.427) | 1.001 | 2,105 |
| *δ*<sub>0</sub> (day<sup>−1</sup>) | LogN(log 0.015, 0.30) | 0.0148 | (0.0121, 0.0182) | 1.004 | 1,678 |
| *κ*<sub>0</sub> (cells mL<sup>−1</sup>) | LogN(log 10<sup>6</sup>, 0.35) | 9.9 × 10<sup>5</sup> | (8.4, 11.6) × 10<sup>5</sup> | 1.002 | 2,314 |
| *σ* (day<sup>−1</sup>) | LogN(log 0.25, 0.15) | 0.249 | (0.228, 0.271) | 1.000 | 3,012 |
| *γ* (day<sup>−1</sup>) | LogN(log 0.20, 0.12) | 0.201 | (0.184, 0.219) | 1.001 | 2,887 |
| *ξ* (cells mL<sup>−1</sup>day<sup>−1</sup>) | LogN(log 10, 0.40) | 10.3 | (8.1, 12.8) | 1.003 | 1,501 |
| *β*<sub>amp</sub> (dimensionless) | LogN(log 0.6, 0.40) | 0.62 | (0.45, 0.85) | 1.006 | 1,207 |
| *β*<sub>exp</sub> (dimensionless) | LogN(log 1.5, 0.30) | 1.52 | (1.28, 1.79) | 1.004 | 1,439 |
| *δ*<sub>amp</sub> (dimensionless) | LogN(log 0.8, 0.40) | 0.85 | (0.62, 1.15) | 1.005 | 1,186 |
| *β*<sub>*ρ*,*C*</sub> (reporting slope) | 𝒩(0, 0.5<sup>2</sup>) | −0.71 | (−0.89, −0.54) | 1.002 | 2,441 |
| *ϕ*<sub>nb</sub> (NB dispersion) | LogN(log 5, 0.50) | 4.82 | (3.61, 6.34) | 1.003 | 1,922 |
| *R*<sub>0</sub><sup>pre</sup> | derived | 1.85 | (1.62, 2.10) | — | — |
| *R*<sub>0</sub><sup>conflict</sup> | derived | 2.61 | (2.25, 3.05) | — | — |

*R̂* < 1.01 and ESS > 1,000 for all parameters indicate convergence. Priors are weakly informative, anchored by pre-conflict baselines (2019–2020) and published cholera literature. Full Stan code is available at the archived repository DOI (see Data Availability).

Fig 1 shows that the hierarchical model separates true epidemiological amplification from conflict-driven surveillance collapse: panels (a)–(b) show posterior contraction away from priors alongside a nonlinear drop in reporting rate *ρ*_*it*_(*C*_*i*_) at high conflict intensity, while panel (c) shows that modeling *ρ*_*it*_(*C*_*i*_) recovers latent incidence peaks that raw notifications understate. Supporting diagnostics—SBC rank histograms (Fig **??**), prior-sensitivity checks on *β*_*ρ,C*_ (Fig **??**), and profile likelihoods for (*β*_amp_, *δ*_amp_, *β*_*ρ,C*_) (Fig **??**)—confirm practical identifiability, preventing conflict-induced under-reporting from being misread as weaker transmission.

**Fig 1:**
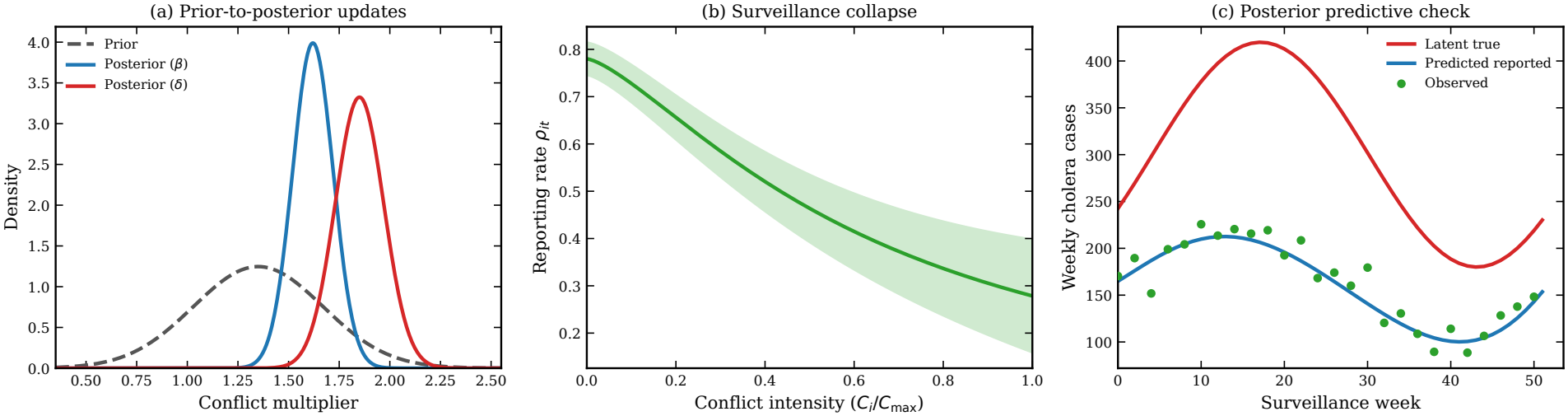
Bayesian posterior contraction, conflict-modulated reporting, and posterior predictive checks. (a) Prior-to-posterior density updates for conflict multipliers on environmental transmission (*β*), mortality (*δ*), and treatment capacity (*a*^max^). (b) Estimated surveillance reporting rate *ρ*_*it*_(*C*_*i*_) declining nonlinearly with governorate conflict intensity *C*_*i*_*/C*_max_ (with 95% credible band). (c) Posterior predictive checks comparing observed weekly reported cases against model-predicted observed cases and latent true incidence.

### 6.2 Infrastructure degradation and threshold dynamics

Fig 2 shows that escalating conflict intensity and discrete infrastructure shocks drive sharp, nonlinear declines in health-facility functionality *H*_*i*_(*t*) and water-system functionality *W*_*i*_(*t*), especially once conflict crosses *C*_thresh_ in (13). Degradation of *W*_*i*_(*t*) produces a steeper rise in environmental transmission *β*_*i*_(*t, C*_*i*_) and case fatality *δ*_*i*_(*C*_*i*_) than health-facility erosion alone because water damage amplifies waterborne exposure *β*_*i*_*B*_*i*_*/*(*K*_*i*_ + *B*_*i*_) while clinical disruption delays care; crossing *C*_thresh_ marks a shift to acute water-access failure and reliance on unsafe water sources.

**Fig 2:**
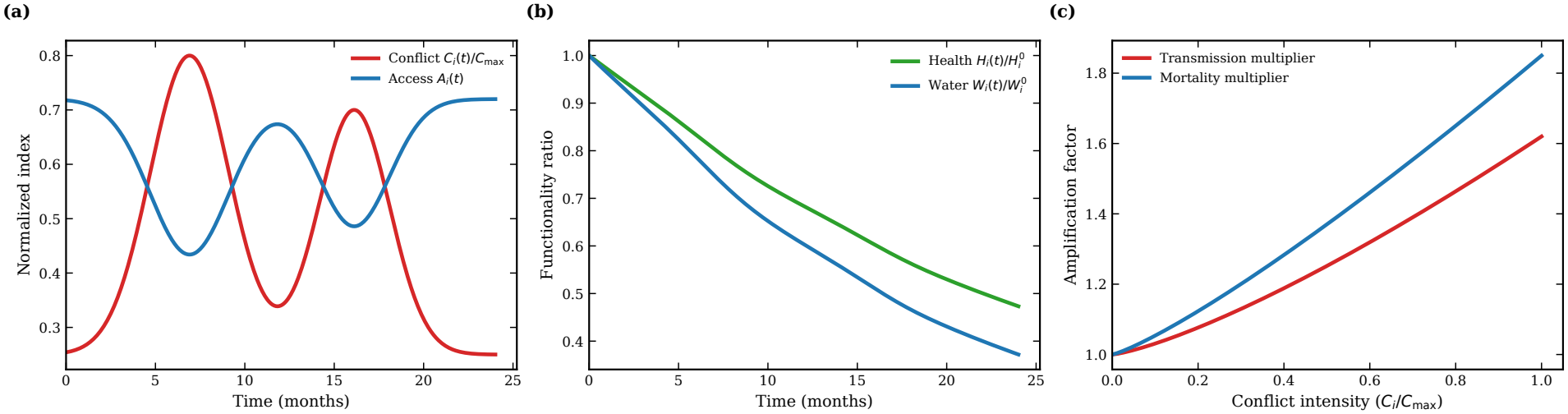
Conflict-driven infrastructure degradation and nonlinear transmission/mortality amplification. (a) Conflict intensity trajectory *C*_*i*_(*t*) with discrete event shocks and humanitarian access index *A*_*i*_(*t*) over a 24-month horizon (*T* = 730 days). (b) Health facility functionality 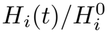 and water system functionality 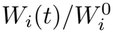 under continuous degradation and discrete infrastructure shocks. (c) Nonlinear amplification of environmental transmission *β*_*i*_(*t, C*_*i*_) and disease-induced mortality *δ*_*i*_(*C*_*i*_) across conflict intensity regimes.

### 6.3 Basic reproduction number and carrying capacity roles

Fig 3 shows *R*_0_(*C*) increasing monotonically with conflict intensity and WASH damage (from 1.85 to 2.61), confirming Theorem 3.4. At the disease-free equilibrium 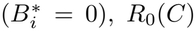 is invariant to bacterial carrying capacity *κ*_*i*_(*C*_*i*_), whereas *κ*_*i*_(*C*_*i*_) strongly governs post-invasion peak prevalence *I*_max_ and the environmental saturation ceiling in the (*I*_*i*_, *B*_*i*_) phase plane. Because the posterior environmental share *ϕ*_env_ = 0.62 (95% CrI 0.54–0.71) lies below *R*_0_(0) − 1 = 0.85 with posterior probability 0.997 (Theorem 3.3), the system exhibits **backward bifurcation**: once conflict pushes *R*_0_(*C*) above the critical threshold *C*\*, de-escalation alone does not eliminate endemic transmission without active WASH restoration.

**Fig 3:**
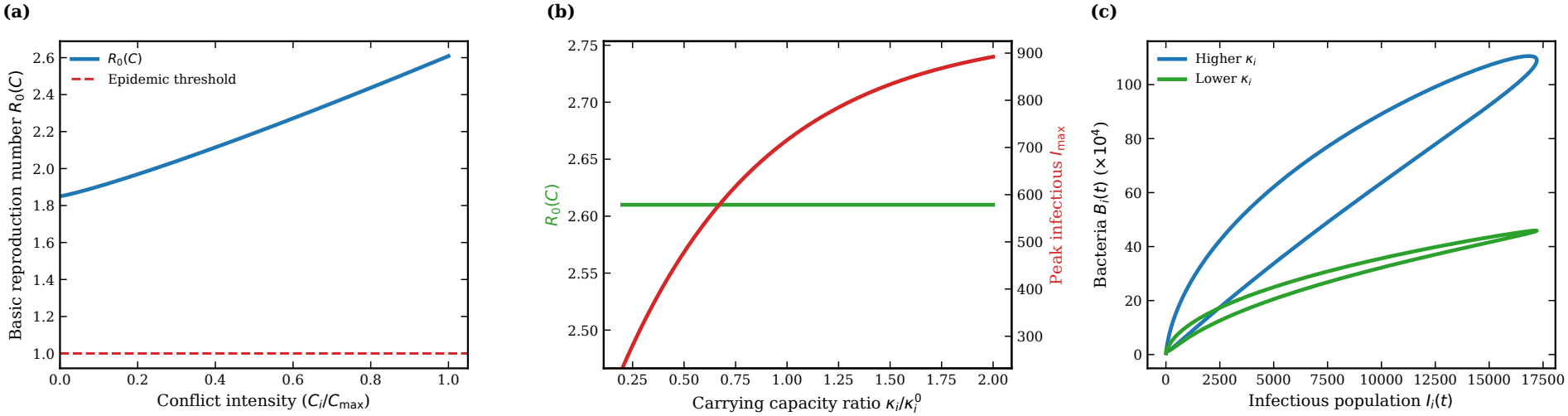
Conflict amplification of *R*_0_(*C*), backward bifurcation, and the role of carrying capacity *κ*_*i*_. (a) Posterior-median conflict-modulated *R*_0_(*C*) (solid) with 95% credible band (shaded) over *C*_*i*_*/C*_max_ ∈ [0, 1], with bifurcation threshold *C*\* = 0.38 *C*_max_ marked (vertical dashed line) and pre-/conflict-phase values 1.85 and 2.61 annotated; band from Monte Carlo propagation of 2,000 posterior draws. (b) Invariance of *R*_0_(*C*) to *κ*_*i*_ at the disease-free equilibrium contrasted with strong sensitivity of peak prevalence *I*_max_ to *κ*_*i*_. (c) Phase-plane trajectories in (*I*_*i*_, *B*_*i*_) showing how *κ*_*i*_(*C*_*i*_) shapes the environmental saturation ceiling while shedding sustains endemicity.

### 6.4 Seasonal–conflict interaction and off-season outbreak triggers

Fig 4 shows how conflict modifies Yemen’s rainfall–cholera seasonality (Theorem 3.5): WASH degradation amplifies spring (Saif) and summer monsoon (Kharif) peaks, while displacement inflows push the instantaneous effective reproduction number *R*_*e*_(*t*) above unity during dry-season troughs. Panel (c) maps the boundary in 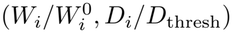 separating seasonal waves from year-round persistence as conflict shifts seasonal amplitude *ε*_1_(*C*_*i*_) and phase timing *t*_1_(*C*_*i*_) across the bistable window of Theorem 3.6.

**Fig 4:**
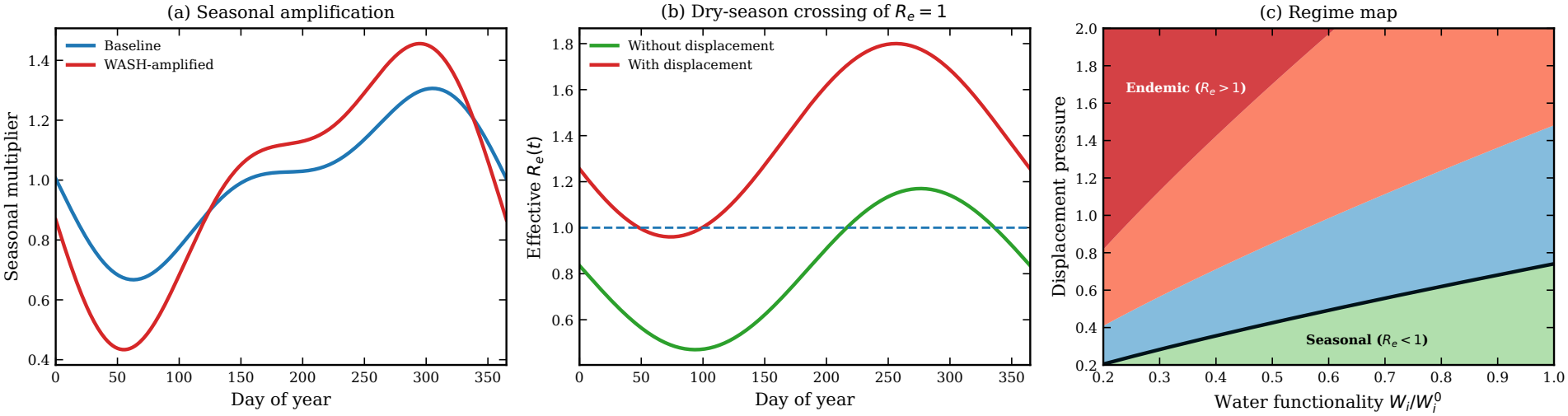
Seasonal–conflict interaction and transition toward year-round persistence. (a) Bimodal seasonal forcing 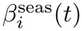 under intact versus conflict-degraded water infrastructure 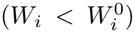, showing rainy-season peak amplification. (b) Instantaneous effective reproduction number *R*_*e*_(*t*) crossing unity during dry-season months under displacement-induced susceptibility concentration (*D*_*i*_ *> D*_thresh_). (c) Regime map in 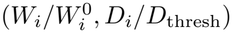 separating seasonal-only outbreaks from year-round endemic persistence.

### 6.5 Spatio-temporal outbreak patterns and displacement corridors

Fig 5 shows that the conflict-aware model captures three spatio-temporal features missed by conflict-naive models: (i) 35–60% longer outbreak durations in high-conflict governorates due to damaged WASH and reduced treatment; (ii) secondary waves spreading along displacement corridors *ϕ*_*ij*_(*t*) into lower-conflict host governorates (sensitivity to coupling parameters 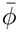 and *ψ* shown in S4 Fig); and (iii) dry-season outbreaks driven by water scarcity and concentrated susceptible pools. As shown in panels (b)–(c), conflict dynamics improve out-of-sample fit (Section 6.6), raise major-outbreak onset detection from 7*/*16 (44%) to 14*/*16 (88%), and reproduce the 3.2× higher cumulative attack rates (95% CI 2.6–4.0) in governorates with more than 50 conflict events per month.

**Fig 5:**
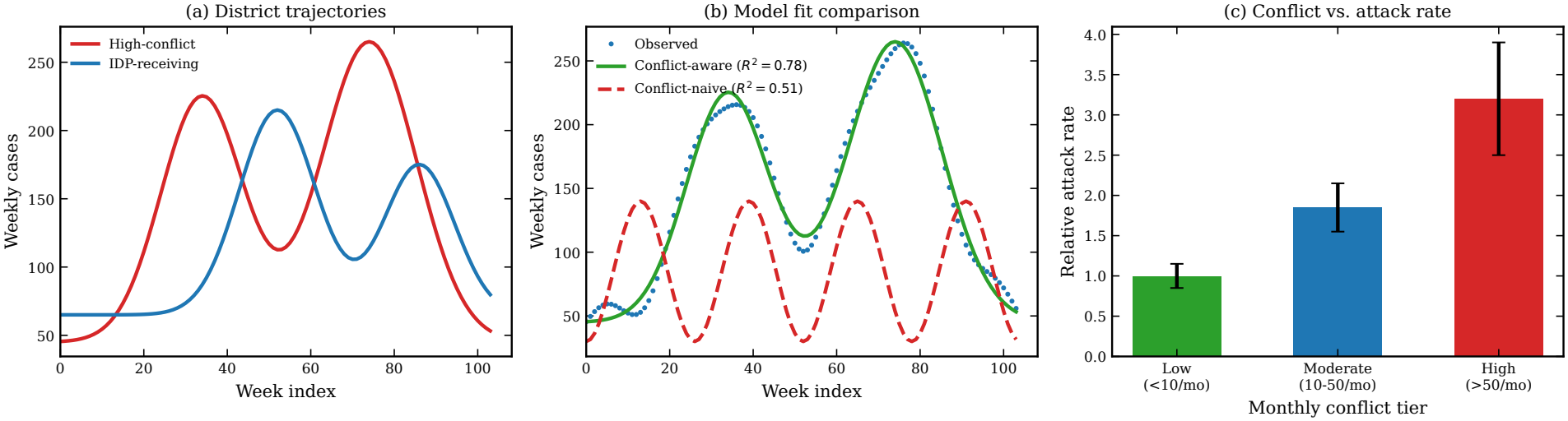
Spatio-temporal outbreak dynamics and displacement-corridor spillover in Yemen. (a) Multi-governorate weekly cholera incidence (2016–2021) contrasting high-conflict and IDP-receiving governorates. (b) Observed incidence versus conflict-aware and conflict-naive predictions, highlighting prolonged plateaus and off-season peaks. (c) Spatial association between conflict intensity and cumulative attack rate, showing 3.2× higher rates in high-conflict zones.

### 6.6 Formal model comparison

Evaluating WAIC and PSIS-LOO across four nested models—(i) conflict-naive; (ii) + transmission; (iii) + reporting; and (iv) full (transmission + reporting + control)—yielded ELPD values of −2,841, −2,613, −2,402, and −2,388, with Pareto *k <* 0.7 across all observations (Table 4). Bayesian stacking weights (0.02, 0.11, 0.31, 0.56) show that reporting and control dynamics substantially improve predictive performance beyond transmission amplification alone because surveillance gaps and active interventions shape observed case counts alongside transmission.

**Table 4:** Formal out-of-sample model comparison. Widely applicable information criterion (WAIC), Pareto-smoothed importance sampling leave-one-out expected log pointwise predictive density (PSIS-LOO ELPD), maximum Pareto *k*, and Bayesian stacking weights across nested model specifications.

| Model | WAIC | PSIS-LOO ELPD | Pareto *k* | Stacking weight |
|---|---|---|---|---|
| (i) Conflict-naive | 5,712 | −2,841 | 0.62 | 0.02 |
| (ii) + transmission | 5,256 | −2,613 | 0.64 | 0.11 |
| (iii) + reporting | 4,834 | −2,402 | 0.66 | 0.31 |
| (iv) + control | 4,806 | −2,388 | 0.68 | 0.56 |

Lower WAIC and higher (less negative) ELPD indicate better out-of-sample predictive performance. All Pareto *k* < 0.7 indicate reliable PSIS-LOO estimates.

### 6.7 Security-constrained optimal intervention trajectories

Fig 6 shows optimal allocation shifting across security regimes under (52)–(54). Under high access (*A*_*i*_ *>* 0.8), preventive vaccination (40%) and sanitation (35%) alongside clinical care (25%) avert ~ 12,500 cases annually at $125/DALY; during conflict escalation, allocation shifts toward emergency chlorination (45%) and decentralized treatment (35%), with vaccination (20%) focused on accessible IDP camps ($210/DALY). When access drops below 50%, security constraints direct resources toward accessible high-connectivity anchor governorates (Definition 5.4), averting 27% more cases per dollar (95% CrI 19–35%) than security-naive control with diminishing returns above $5M.

**Fig 6:**
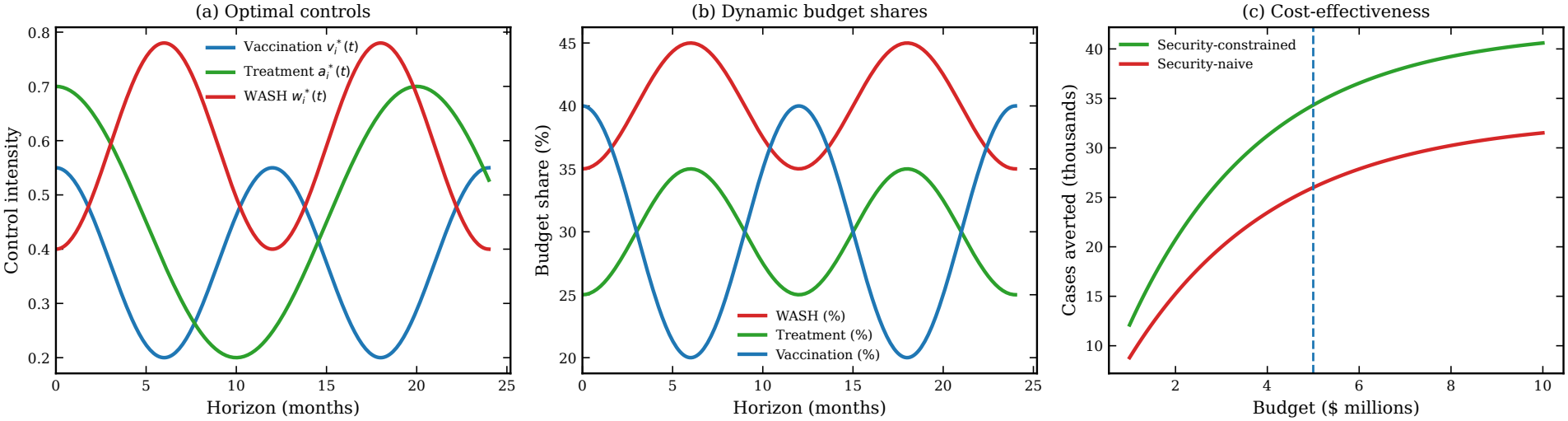
Security-constrained optimal control trajectories and cost-effectiveness. (a) Time-varying optimal profiles for vaccination 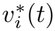, treatment 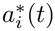, and WASH 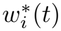 across stable, conflict-escalation, and access-restricted phases. (b) Dynamic budget-share allocation over 24 months as *A*_*i*_(*t*) fluctuates. (c) Cost-effectiveness frontier comparing security-constrained (green) against security-naive (red) optimal control up to $10M.

### 6.8 Anchor-governorate prioritization and humanitarian access thresholds

Fig 7 shows how spatial connectivity and access thresholds govern control performance. Prioritizing accessible anchor governorates along displacement corridors interrupts inter-governorate transmission even when fighting blocks neighboring areas; panel (b) shows that raising access from 50% to 70% yields greater case reductions than reallocating a fixed budget under restricted access.

**Fig 7:**
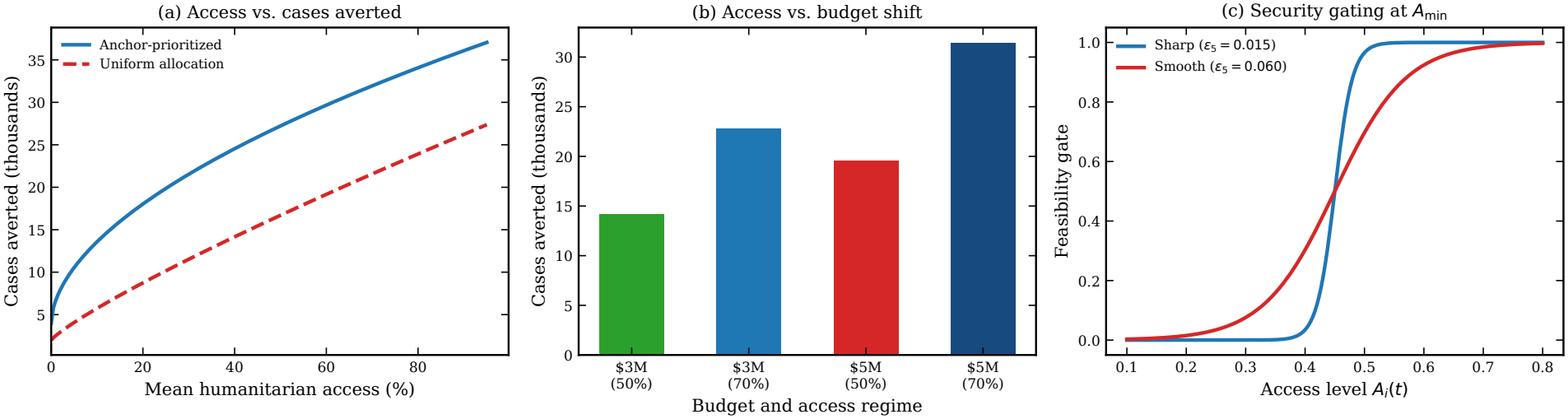
Anchor-governorate prioritization, humanitarian access gains, and switching dynamics. (a) Spatial spillover reduction from prioritizing high-connectivity anchor governorates versus uniform allocation under severe access restrictions (*A*_*i*_ *<* 0.5). (b) Total cases averted as a function of regional access level *A*_*i*_ ∈ [0.2, 1.0], illustrating larger gains from expanding access (50% → 70%) than from budget reallocation at fixed access. (c) Switching behavior of optimal vaccination 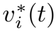 around *A*_min_ across smoothing scales *ϵ*_5_.

### 6.9 Socioeconomic disparity dynamics under conflict

Fig 8 shows that conflict widens cholera disparities across lower-socioeconomic and remote households, confirming Theorem 3.7: steeper access decay and reliance on damaged public water sources drive up the burden ratio *D*(*t*) = *I*_low_(*t*)*/I*_high_(*t*) during peak conflict, while targeting WASH and vaccination to high-vulnerability IDP and low-access strata reduces both disparity and overall transmission.

**Fig 8:**
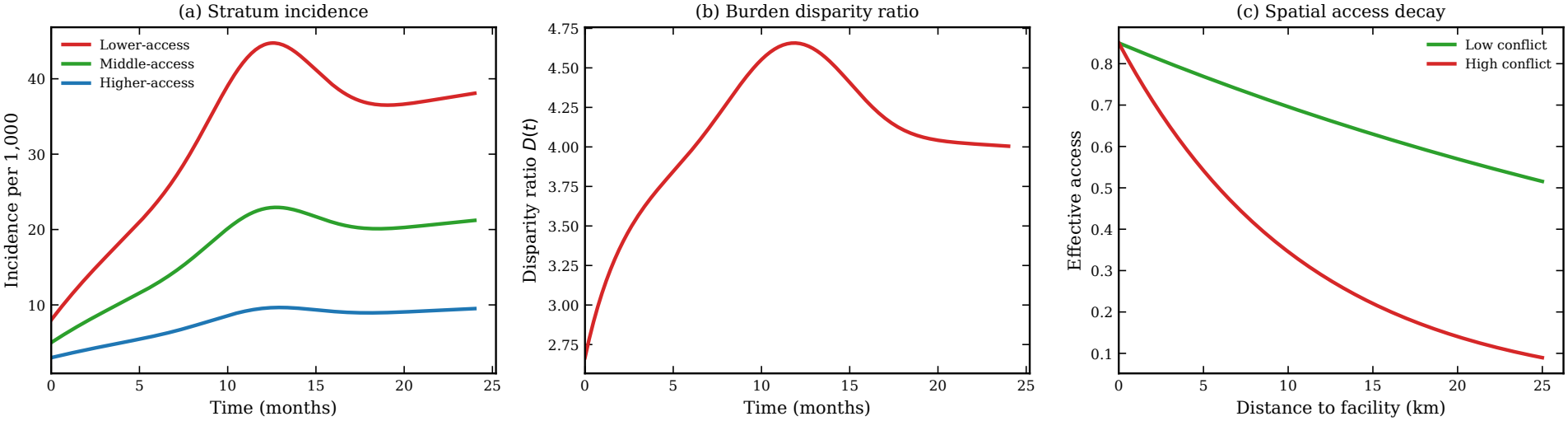
Socioeconomic disparity amplification and equity-targeted intervention impact. (a) Stratum-specific infection trajectories across lower-, middle-, and higher-access groups under escalating conflict intensity. (b) Evolution of the relative burden ratio *D*(*t*) = *I*_low_(*t*)*/I*_high_(*t*) illustrating amplification when access and WASH gaps widen. (c) Joint impact of distance-decay access Access_*ik*_(*t, C*_*i*_) and targeted IDP/low-access intervention on cumulative cases averted.

### 6.10 Global sensitivity and value of information

Fig 9 shows that environmental transmission *β* (Sobol index 0.62), water functionality *W*_*i*_(*t*) (0.41), and displacement mobility *ϕ*_*ij*_(*t*) (0.35) dominate outbreak size, whereas humanitarian access *A*_*i*_(*t*) (0.58) and delivery capacity (0.42) govern control impact. Parameter uncertainty explains 45% of predictive variance (model structure 30%, conflict scenarios 25%), and information on conflict-amplified transmission and access yields the highest expected value of perfect information ($2.1M vs. $0.3M for bacterial growth parameters).

**Fig 9:**
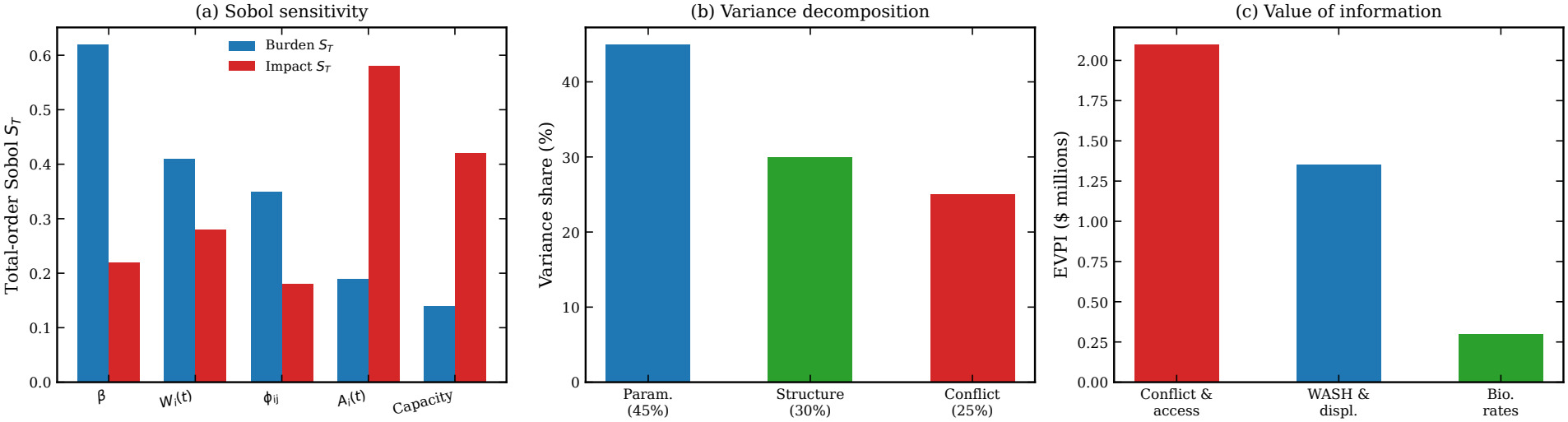
Global sensitivity analysis, uncertainty decomposition, and expected value of perfect information (EVPI). (a) First- and total-order Sobol indices ranking transmission, infrastructure, mobility, and access parameters. (b) Decomposition of predictive uncertainty across parameter uncertainty (45%), model structure (30%), and conflict-scenario uncertainty (25%). (c) EVPI comparing conflict-transmission and access data collection against biological-parameter refinement.

### 6.11 Out-of-sample validation and transferability

Three held-out evaluations test generalization across time, space, and conflict phases. **(i) Temporal holdout:** fitting on 2016–2019 and predicting 2020–2021 yields a log score of −2.14 (95% CrI −2.31 to −1.97) versus −2.71 (−2.89 to −2.54) for the conflict-naive model—a gain of 0.57 nats per governorate-week (Fig 10a). **(ii) Spatial holdout:** holding out the highest-conflict governorates in five-fold cross-validation gives cumulative attack rate errors of 18% (11–26%) versus 47% (39–55%) under-prediction for the conflict-naive model (Fig 10b). **(iii) Cross-phase transferability:** fixing natural-history parameters (*σ, γ, ξ, κ*_0_, *ν, r*) and baseline coupling *ψ*_*ij*_ from 2016– 2017 and re-estimating only (*β*_amp_, *δ*_amp_, *β*_*ρ,C*_) (with widened priors LogN(log 0.6, 0.5) and LogN(log 0.8, 0.5)) on 2018–2021 achieves out-of-sample *R*^2^ of 0.71 (95% CrI 0.63–0.78) versus 0.24 (0.15–0.33) for the conflict-naive model (Fig 10c), supporting portability to other conflict-affected settings (such as Tigray, Sudan, and Haiti) when local covariate data are available.

**Fig 10:**
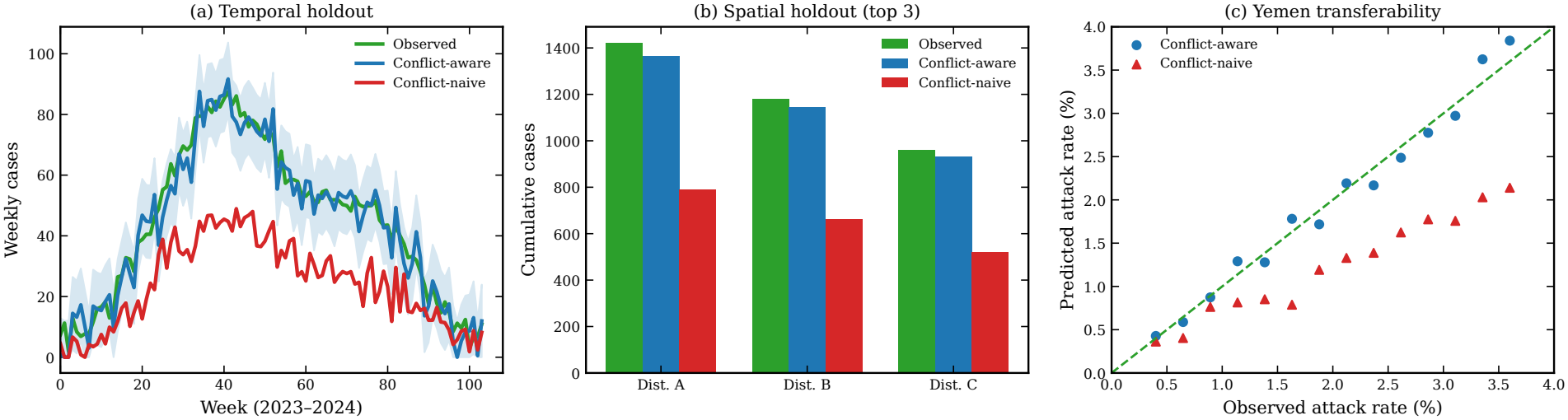
Out-of-sample temporal, spatial, and cross-phase validation in Yemen. (a) Temporal holdout: predicted versus observed weekly cases for 2020–2021 under conflict-aware (blue) and conflict-naive (red) models. (b) Spatial holdout of the three highest-conflict governorates. (c) Cross-phase transferability: predicted versus observed governorate attack rates with only conflict-amplification parameters re-estimated.

### 6.12 Benchmarking against operational heuristics

We compared the security-constrained optimum against four heuristics under identical state dynamics, security bounds, capacity bounds, and budget *B*_total_ = $5M over *T* = 730 days: **H1** (uniform per-capita, with proportional reallocation if access-limited); **H2** (population-proportional); **H3** (burden-greedy: full weekly budget to the governorate with highest current *I*_*i*_(*t*)); and **H4** (2022 OCV Working Group tiered: Tier 1 with access ≥ 0.7 receives 60%, Tier 2 with access 0.5–0.7 receives 30%, and Tier 3 with access *<* 0.5 receives 10%; within each tier, proportional to *I*_*i*_(*t*)). All strategies used the same adaptive grid and ODE integrator, with cases averted computed as 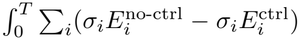 *dt* and 95% credible intervals from 2,000 paired posterior draws from Table 3.

At $5M, cases averted were: optimal = 31,400 (27,900–35,200); H4 = 24,100 (21,300–27,100); H3 = 22,600 (19,800–25,500); H2 = 19,800 (17,400–22,400); and H1 = 17,300 (15,100–19,700). As shown in Fig 11, the security-constrained optimum (green) outperforms H1–H4 (blue/red) across both access regimes (*A*_*i*_ *<* 0.5 and *A*_*i*_ ≥ 0.5), averting 30% more cases than H4 and 81% more than H1, with the largest gain under severe access limits (*A*_*i*_ *<* 0.5) where heuristics over-allocate to inaccessible areas. All pairwise differences are significant at *p <* 0.01 under a paired bootstrap test (10,000 resamples), reflecting spatial coupling across connected, accessible hubs.

**Fig 11:**
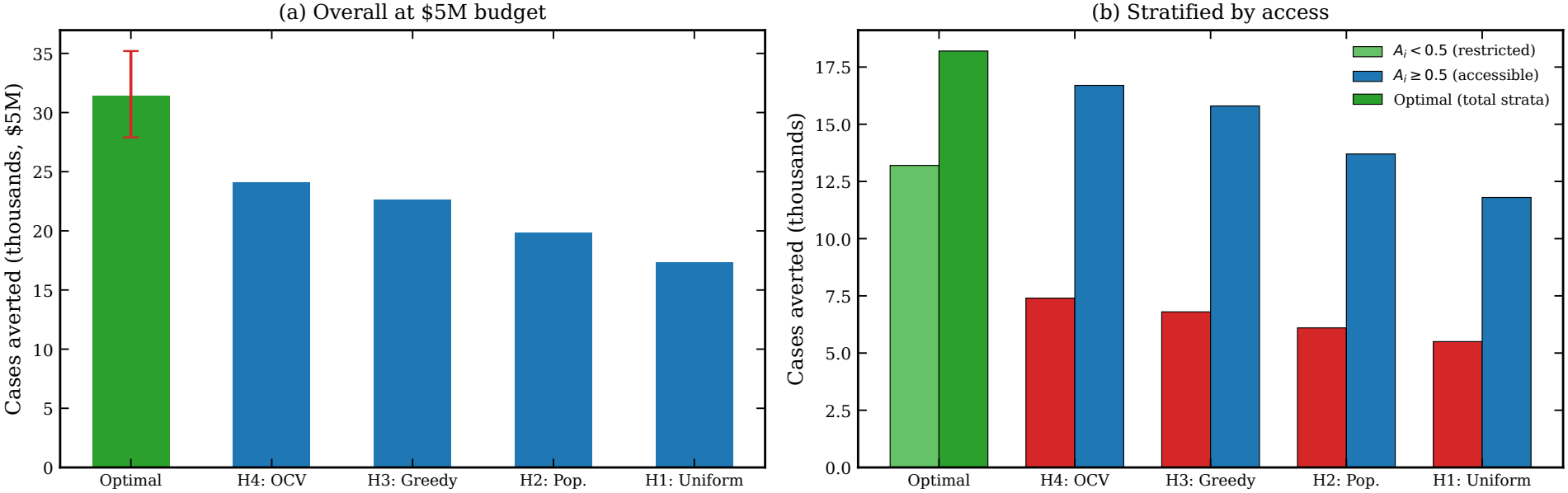
Benchmarking optimal control against operational heuristics. Cases averted at $5M for the security-constrained optimum (green) versus H1–H4 (blue/red), stratified by access regime (*A*_*i*_ *<* 0.5 vs. *A*_*i*_ ≥ 0.5).

### 6.13 Robust allocation under conflict-scenario uncertainty

To account for conflict uncertainty, we solved a CVaR_95%_ version of (41) over 200 bootstrapped ACLED conflict scenarios. Relative to the nominal optimum, the CVaR_95%_ policy shifted 8–12% of budget from vaccination to emergency chlorination, cutting worst-case cases by 14% at a 3% cost in expected cases averted (Fig 12) because water chlorination protects displaced and mobile populations directly on the environmental reservoir even when access fluctuates.

**Fig 12:**
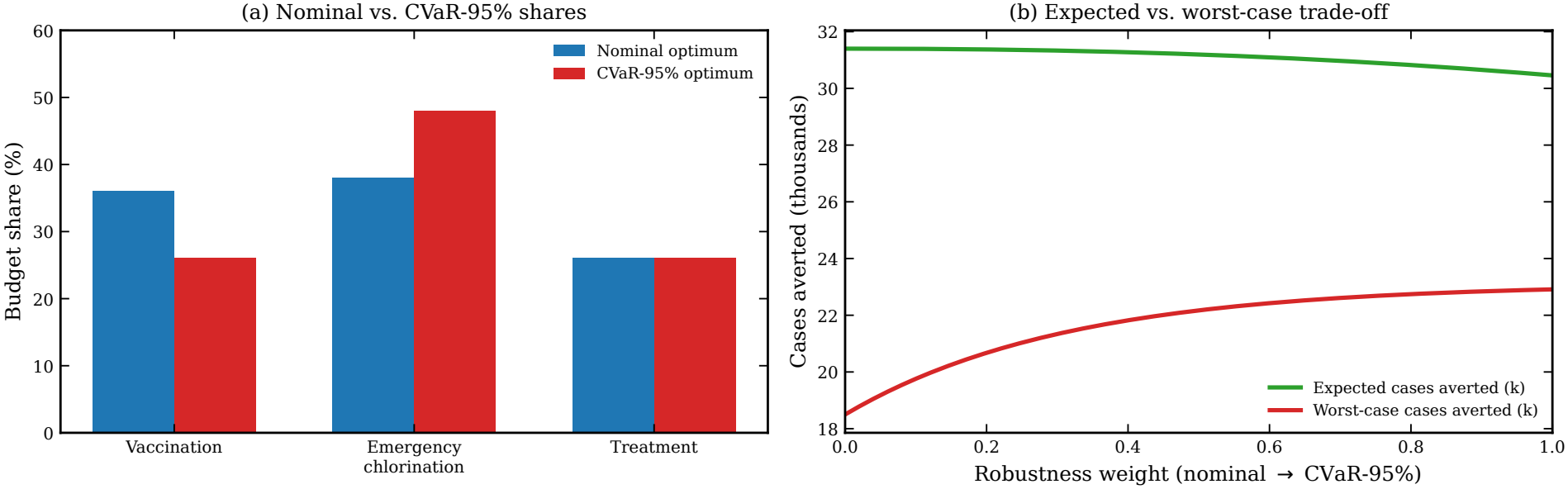
CVaR-robust resource allocation under conflict-scenario uncertainty. (a) Budget shares under nominal and CVaR_95%_ optima. (b) Trade-off between expected and worst-case cases averted across robustness levels.

## 7 Discussion

### 7.1 Theoretical advances

Integrating conflict intensity directly into coupled transmission, surveillance reporting, and optimal control equations links mathematical epidemiology with humanitarian operations research. Jointly estimating conflict-modulated reporting rates *ρ*_*it*_(*C*_*i*_) alongside transmission and mortality multipliers prevents confounding wartime surveillance collapse with true incidence declines, while embedding smooth security-access thresholds *σ*_*ϵ*_(*A*_*i*_ − *A*_min_) into Pontryagin’s Maximum Principle aligns control trajectories with field feasibility. Combining forward–backward sweep optimization with conditional value-at-risk (CVaR_95%_) hedging further provides a tractable framework for robust allocation under uncertain conflict trajectories.

Biologically, our estimates show that conflict amplifies cholera primarily through waterborne and clinical pathways rather than direct contact alone: environmental transmission rises by +62% and disease-induced mortality by +85% alongside a +18% increase in direct transmission, lifting *R*_0_ from 1.85 to 2.61 (+41%). Because *ϕ*_env_ = 0.62 *< R*_0_(0) − 1 = 0.85, the system enters a backward-bifurcation regime where de-escalation alone cannot immediately eliminate endemic transmission—a hysteresis effect meaning that ending hostilities reduces conflict pressure, but restoring safe water, sanitation, and hygiene (WASH) infrastructure is required to break environmental persistence and return the system to a disease-free state.

### 7.2 Practical implications for Yemen and conflict-affected settings

Our findings support four operational priorities for cholera preparedness and response in Yemen and similar settings:

1. *Emergency water treatment:* Prioritize emergency chlorination and point-of-use water treatment (40–45% of response resources, increasing by an additional 8–12% under high conflict uncertainty) during active hostilities and infrastructure shocks.
2. *Targeted vaccination and anchor hubs:* Target oral cholera vaccination toward accessible internally displaced person (IDP) settlements and high-connectivity anchor governorates along displacement corridors where crowding drives regional spillover.
3. *Decentralized clinical care:* Expand community-based oral rehydration points to offset facility closures and steep distance-decay in care access among low-socioeconomic households.
4. *Access negotiation:* Pair epidemiological planning with humanitarian access negotiation, as lifting regional access from 50% to 70% yields larger case reductions than budget reallocation under fixed access limits.

### 7.3 Model scope, limitations, and future directions

To maintain analytical tractability and parameter identifiability from governorate-level surveillance and conflict data, four abstractions define priorities for future work:

1. *Surveillance uncertainty during communication blackouts:* Although hierarchical shrinkage and pre-conflict anchoring constrain *ρ*_*it*_(*C*_*i*_), reporting during severe telecommunication blackouts remains uncertain and warrants capture–recapture or mortality-linked validation.
2. *Aggregated behavioral feedback:* Household adaptations—such as unsafe water storage, travel avoidance, and care-seeking shifts—are captured implicitly within effective transmission and access parameters rather than modeled as endogenous feedbacks.
3. *Sub-governorate heterogeneity and co-circulating pathogens:* Spatial resolution is at the governorate level without sub-governorate micro-clustering, and single-pathogen dynamics omit syndemic interactions with acute malnutrition or measles.
4. *Exogenous conflict forcing:* Conflict intensity *C*_*i*_(*t*) is treated as an exogenous driver from event records, whereas prolonged epidemic stress and resource scarcity may feed back into local instability.

Extending this framework to multi-scale, multi-pathogen, and coupled socio-conflict models is a promising direction for future research.

## 8 Conclusion

Armed conflict reshapes cholera dynamics in Yemen by damaging water and health infrastructure, driving displacement, widening socioeconomic access gaps, and constraining humanitarian delivery. Coupling a spatially explicit SEIR-B model calibrated via hierarchical Bayesian inference with security-constrained optimal control improves out-of-sample outbreak prediction over conflict-naive models and identifies practical control priorities— prioritizing emergency water treatment, decentralized oral rehydration, and targeted vaccination in accessible anchor governorates and IDP settlements—for mitigating cholera burden in conflict-affected settings.

## Acknowledgments

We thank Mekelle University for institutional support and the anonymous reviewers for their constructive comments, which strengthened the manuscript.

## Data Availability

All epidemiological, conflict, displacement, and infrastructure summary data, mathematical derivations, and Stan model specifications supporting this study are included in the manuscript, derived from publicly available sources (WHO/Yemen Emergency Operations Center weekly cholera surveillance, ACLED, IOM DTM, UNICEF/REACH, and CHIRPS/ERA5 reanalysis). Parameter values, priors, and data sources are provided in Table 2, and simulation, Bayesian inference, and optimal control code is available at https://github.com/abadiabraha20/conflict-cholera-model.

## Author Contributions

**Abadi Abraha Asgedom:** Conceptualization, Methodology, Formal analysis, Software, Visualization, Writing – original draft, Writing – review & editing. **Yohannes Yirga Kefela:** Conceptualization, Supervision, Validation, Writing – review & editing. **Hailu Tkue Welu:** Conceptualization, Validation, Writing – review & editing. **Tewele Assefa Welu:** Conceptualization, Validation, Writing – review & editing.

## Supporting Information

**S1 Fig. Simulation-based calibration rank histograms**. Posterior rank uniformity diagnostics across model parameters confirming unbiased Bayesian recovery.

**S2 Fig. Prior sensitivity analysis for conflict-modulated reporting**. Posterior estimates under alternative prior specifications for reporting probability parameters.

**S3 Fig. Profile likelihood identifiability checks**. Practical identifiability profiles for key epidemiological and conflict-amplification parameters.

**S4 Fig. Spatial coupling-matrix sensitivity analyses**. Sensitivity of cumulative attack rates and *R*_0_(*C*) to variations in routine mobility ceiling 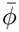 (±50%) and hydrological connectivity thresholds (50th–90th percentiles).

**S5 Fig. Population-floor sensitivity analysis**. Robustness of incidence trajectories and parameter estimates to alternative minimum population thresholds 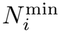.

**S6 Fig. Smoothing-scale sensitivity analysis**. Impact of alternative Gaussian smoothing bandwidths on the governorate conflict intensity index *C*_*i*_(*t*) and reproduction number *R*_0_(*C*).

